# The arginine-hypusine metabolic axis is crucial for T cell homeostasis and anti-inflammatory responses

**DOI:** 10.64898/2026.12.15.773615

**Authors:** Marcin M. Kamiński, Katherine C. Verbist, Clifford S. Guy, Gustavo Palacios, Mark J. Chen, Suresh Poudel, Laura J. Janke, Halime Kalkavan, Douglas R. Green

## Abstract

Restricting the availability of the amino acid arginine, e.g. by macrophage arginase, is an important natural process that inhibits T cell function. Arginine, as a precursor of the intracellular polyamine pool, contributes to formation of a non-classical amino acid, hypusine. The generation of hypusine at a single lysine residue (K50) of the elongation factor eIF5A activates the protein to promote translation. Here, we show that the proliferation block in T cells induced by arginine deprivation results from decreased polyamines and thus decreased hypusination of eIF5A. In murine T cells, hypusination deficiency by ablation of dyhydroxyhypusine synthase (DHPS) leads to impaired proliferation *via* downregulated synthesis of c-Myc, translation of which depends on eIF5A. Consequently, animals in which ablation of DHPS is restricted to T cells develop inflammatory bowel disease, regulatory T cell (Treg) dysfunction, and impaired proliferation of CD4^+^ and CD8^+^ αβ TCR T cells with concomitant expansion of CD4^+^ and CD8^+^ αβ and γδ T cells that escape deletion and cause gut inflammation. Furthermore, restricting ablation of DHPS to natural regulatory Treg similarly resulted in Treg dysfunction and a T cell-mediated inflammatory disease. Thus, the cytostatic effect of a low concentration of arginine is largely caused by decreased hypusination and Treg function depends on hypusination of eIF5A and intact c-Myc synthesis.

## I. Introduction

Arginine (Arg) is defined as a semi-essential amino acid, as it acts as a mediator of nitrogen disposal via the urea cycle, a source for nitic oxide (NO) or citrulline and contributes to the replenishment of the creatine, proline and glutamate pools. Importantly, after de-carboxylation via ornithine decarboxylase (ODC), Arg is also a precursor for the synthesis of the biogenic polyamines putrescine, spermidine and spermine. Given these varied and vital metabolic roles, it is perhaps not surprising that arginine deprivation induces cytostasis in activated T cells and as such acts as a common mechanism for immune regulation. For example, in M1-like macrophages, Arg is channeled towards NO synthesis for pro-inflammatory signaling, while in M2-like macrophages Arg is digested by high levels of arginase 1 (Arg1) that is also secreted to dampen T cell proliferation, directly affecting responses to infections and cancers^1,2^.

Several molecular mechanisms have been explored as mediators of T cell cytostasis induced by Arg deprivation. Early studies reported that Arg starvation leads to a down-regulation of surface expression of CD3ζ chains, thus inhibiting TCR signaling ^2^. Initially it was also described that activation of GCN2 kinase by low Arg availability results in an inability of T cells to up-regulate cyclin D3 and cyclin-dependent kinase 4 (cdk4) ^3^, but a subsequent study demonstrated that GCN2-deficient T cells also undergo cell cycle arrest upon Arg starvation ^4^. Finally, Arg is known to be among the amino acids that control mTORC1 activity, both by the binding of Arg by CASTOR1^5^ and Arg transport through SLC38A9 from the lysosome to the cytosol ^6^. It is unclear, though, to what extent these effects on mTORC1 activity contribute to a cell cycle block, and overall, the exact mechanism of Arg deprivation-induced cytostasis of T cells remains elusive.

Among the varied fates of intracellular Arg, metabolism via ODC is the shortest route to polyamine synthesis. Of these, spermidine is of particular importance, since, aside from having the typical regulatory property of binding macromolecules, it is directly involved in the methionine cycle and the hypusination pathway. Hypusination is a highly conserved pathway consisting of two metabolic enzymes: deoxyhypusine synthase (DHPS) and deoxyhypusine hydroxylase (DOHH), which together mediate a post-translational modification on a lysine residue (K50) of only one protein, eIF5A, into the non-classical amino acid hypusine. Hypusination activates eIF5A, which serves as a translational elongation factor preventing ribosomal stalling that may occur on poly-proline stretches of mRNA ^7^. Recent studies, however, show that in eukaryotes the facilitation of translation of poly-proline repeats may not require eIF5A, and eIF5A prevents ribosomal stalling in a broader context that is likely tissue-specific ^8,9^. It has also been shown that hypusination of eIF5A plays a role in translational start codon choice ^10^.

In many cellular systems, hypusination is indispensable for cellular survival. For example, yeast lacking eIF5A or hypusination enzymes do not grow ^11^, and constitutive genetic knock-outs (KO) of the requisite enzymes in mice are lethal ^12^. Although recent studies show roles for hypusination in maintaining mitochondrial respiration in kidney cells and macrophages and the regulation of T cell differentiation ^13–16^ particularly in the differentiation of CD4 T cells (which skew towards a pro-inflammatory phenotype in the absence of DHPS) ^14^, hypusination is generally thought to regulate cell cycle progression. While hypusination of eIF5A was initially discovered in rapidly activated, proliferating lymphocytes ^17^, it is critical for the proliferation of pancreatic β-islet cells, and treatment with the DHPS inhibitor GC7 results in a proliferation block in a number of different cell lines ^18,19^. Thus, hypusination may be essential for the proliferation of T cells.

In the present study we interrogated reduced hypusination as a mechanism for the cytostasis of T cells upon Arg depletion and the consequences of this pathway for T cell differentiation. We found that in T cells, decreased hypusination correlates with halted proliferation upon Arg deprivation, which was restored by putrescine availability. Concordantly, proliferation of T cells is also blocked by inhibition or ablation of DHPS. Lack of proliferation in DHPS-deficient T cells indicates that hypusination is indispensable for cell cycle progression, which was transiently restored by the introduction of hypusinated (but not non-hypusinated) eiF5A. Thus, decreased hypusination contributes to the T cell cytostasis induced by Arg depletion. Furthermore, CD4-Cre^+^ *Dhps*^f/f^ mice develop an inflammatory bowel disease (IBD)-like pathology as a consequence of regulatory T cell (Treg) dysfunction^18^. Lack of Treg-mediated control in these animals led to activation and proliferation of WT “escapee” αβ T cells, as well as expansion of pro-inflammatory intestinal γδ T cells that did not delete the *Dhps* gene. Restriction of DHPS ablation to the Treg population via FoxP3-Cre^+^ *Dhps^f/f^* similarly resulted in autoimmune disease and a ‘scurfy” phenotype – a typical consequence of Treg dysfunction ^20^. Abrogation of hypusinaton in Treg resulted in decreased c-Myc levels that disturb differentiation and activation of natural Treg (nTreg) and led to a phenotype closely resembling Treg dysfunction previously reported for Treg deficient in c-Myc ^21^. Our results inform the role of the Arg-hypusine axis in T cell biology.

## Results

### Deprivation of extracellular arginine leads to decreased hypusination and blocks proliferation of activated T cells

Uptake of extracellular arginine (Arg) by Jurkat T cells or by activated, proliferating murine T cells contributes to the intracellular polyamine pool, as indicated by conversion of ^13^C-U-Arg into ^13^C-U-labelled polyamines (Fig. 1A and Sup. Fig. 1A) and by a decrease in the intracellular polyamine concentrations upon deprivation of extracellular Arg (Fig. 1B). We activated murine T cells with anti-CD3/CD28 for 48 hours and then deprived them of Arg. As previously established, depletion of extracellular Arg led to rapid cytostasis of the activated T cells, which was reversed by citrulline supplementation, leading to Arg re-synthesis (Sup. Fig. 1B) ^22^. This block in proliferation induced by depletion of extracellular Arg coincided with decreased hypusination of eIF5A (Fig. 1C). Conversely, the competitive hypusination inhibitor, GC7, added 48 hrs post-activation, induced a proliferation block that could be overcome by addition of a high concentration of Arg (Sup. Fig. 1C). While cell cycle arrest of proliferating cells can be mediated by the tumor suppressor, p53, the effects of Arg deprivation were not affected by p53 status (Sup. Fig. 1D).

**Figure 1.**
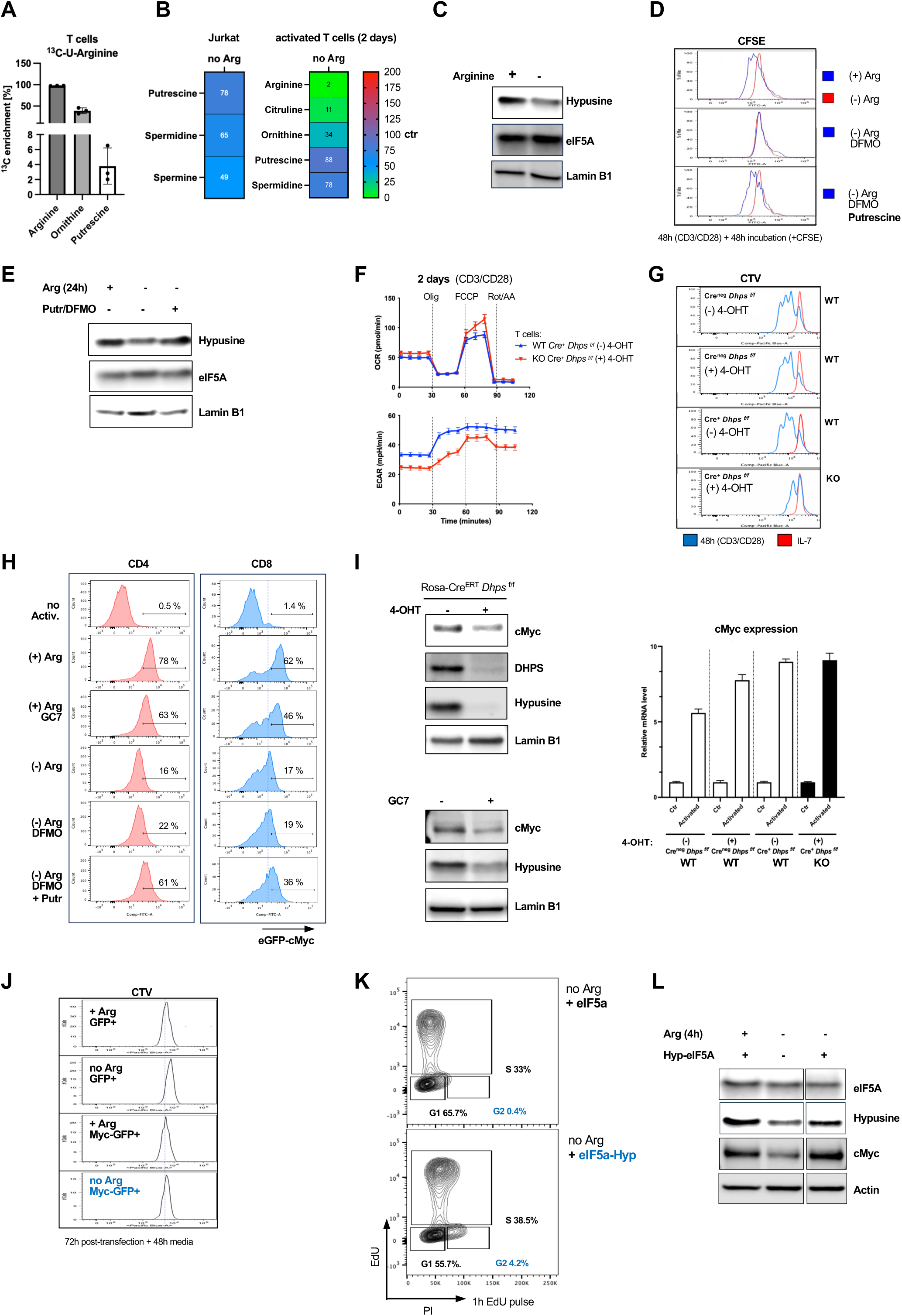
Arg-deprivation dependent or independent decrease in hypusination elevates ratio of long-to-short c-Myc isoforms and blocks proliferation of activated T cells. **A**, Enrichment of ^13^C-U-Arginine, ^13^C-Ornithine, ^13^C-Putrescine in 48 h CD3/CD28-activated T cells after 16h incubation in ^13^C-U-Arg medium. B, Relative concentrations of polyamines in Jurkat T cells after 16 h of incubation in Arg-deprived medium (no Arg) and 48 h CD3/CD28-activated T cells after 24 h of incubation in no Arg medium or no Arg medium (when intracellular Arg levels dropped to 3% of control or below). C, Levels of eIF5A1/2 and hypusine in CD3/CD28 activated T cells (2 days, standard medium) and cultured in +/− Arg medium for 10 h. D, E, CD3/CD28-activated T cells (2 days, standard medium) were: (D) stained with CFSE and 2 days-incubated in Arg-sufficient or Arg-deficient medium +/− DFMO (3 mM) + 8 mM Putrescine or (E), levels of eIF5A1/2 and hypusine were checked by WB. F, G, T cells were treated +/− 4-OH-tamoxifen (4-OHT, 6-7 days, 500 nM, *in vitro*; Rosa-CreERT^+^ *Dhps*^f/f^ (KO, + 4-OHT), Rosa-CreERT^neg^ *Dhps*^f/f^ (WT, +/− 4-OHT) or Rosa-CreERT^+^ *Dhps*^f/f^ (WT, - 4-OHT)), CD3/CD28-activated for 2 days and: OCR/ECAR was measured by Seahorse respirometry (F) or proliferation was assessed by CTV staining (G); IL-7-treated cells shown as non-activated control. H, EGFP-cMyc transgenic T cells were CD3/CD28-activated for 1 day in Arg-sufficient (+ Arg) or Arg-deficient (− Arg) media +/− 3mM DFMO +/− 1mM Putrescine or GC7 (25 μM, 7 h) and EGFP-cMyc levels were measured by FACS. I, Levels of canonical (cMyc 2) proteins in: upper, left panel, 4-OH-tamoxifen +/− (6 days, 500 nM, *in vitro*) Rosa-Cre-ER DHPS KO or WT T cells after CD3/CD28-activation for 2 days or lower, left panel, WT T cells CD3/CD28-activated for 2 days and then treated +/− GC7 (25 μM, o/n). Right panel, qRT-PCR assessed levels of cMyc mRNA +/− 2h CD3-mediated activation (10 µg/ml plate-bound anti-CD3 antibody). J, Jurkat T cells transfected with GFP or GFP-c-Myc short expressing plasmids were stained with CTV and transferred to media +/− Arg. K, L, Jurkat T cells were transfected with hypusinated (Hyp eIF5A) or non-hypusinated (No Hyp eIF5A) eIF5A protein and incubated in Arg-deficient (− Arg) or Arg-sufficient (+ Arg) media for 4 h. K, Cell cycle analysis after PI and EdU staing (1h EdU pulse). L, cMyc and hypusination levels.

To determine whether impairment of polyamine metabolism and the resultant decrease in hypusination play a decisive role in Arg depletion-mediated T cell cytostasis, we performed a rescue experiment by supplementing putrescine to restore polyamine levels. T cells were activated for 48 hrs and then deprived of Arg, with or without the addition of putrescine and DFMO (an ornithine carboxylase inhibitor). We observed that putrescine/DFMO treatment successfully prevented the proliferation block caused by Arg deprivation and resulted in the re-establishment of hypusine levels (Fig. 1B,D, Sup. Fig. 1E). Thus, low extracellular Arg leads to decreased proliferation that is associated with decreased eIF5A hypusination and prevented by addition of polyamines.

### Pharmacological inhibition of hypusination, genetic ablation of DHPS, or Arg deprivation result in decreased c-Myc levels

It has been reported that ablation of hypusination leads to reduced mitochondrial respiration ^13,15^, which could result in decreased proliferation. We generated an acute model of DHPS ablation using Rosa-Cre^ERT^ *Dhps*^f/f^ T cells and activation of the Cre with 4-hydroxytamoxifen *in vitro*. We then tested oxygen consumption rate (OCR) and extra-cellular acidification rate (ECAR) parameters in activated T cells (Fig. 1F, Sup. Fig. 1F). While we did not observe an effect of DHPS ablation on OCR, ECAR levels were reduced in activated T cells lacking DHPS, in line with an observed impairment in proliferation of all major αβ and γδ T cell subsets without significantly increased cell death (Fig. 1G, Sup. Fig. 1G).

Since c-Myc is a major mediator of a metabolic shift towards glycolysis in activated T cells ^23^, we asked whether hypusination influences c-Myc translation. In human cell lines, hypusination was reported to determine an alternative start codon choice for translation of c-Myc ^10^. Inhibition of hypusination resulted in increased synthesis of the longer, non-canonical c-Myc isoform (c-Myc 1) and decreased synthesis of the shorter canonical c-Myc isoform (c-Myc 2), which was associated with decreased proliferation ^24,25^. Another study using murine and human cancer cells demonstrated that hypusinated eiF5a is crucial for general c-Myc translation (both c-Myc 1 and 2 isoforms) due to prevention of ribosomal stalling induced by ribosomal pausing motifs found in the protein coding sequence ^26^. Furthermore, hypusination was reported to be critical for maintenance of Myc-driven lymphoma ^27^. To test if the Arg-polyamine-hypusination axis regulates overall c-Myc levels in activated T cells, we utilized cells from mice in which EGFP was fused to the endogenous c-Myc protein ^28^ (Fig. 1H). T cells activated under Arg-deficient culture conditions displayed lower levels of c-Myc when compared with Arg-sufficient conditions. However, when Arg-deficient medium was supplemented with putrescine/DFMO, c-Myc levels were elevated (Fig. 1H, Sup. Fig. 1H). Similarly, the inhibition of hypusination in activated T cells using a brief GC7 treatment down-regulated c-Myc (Fig. 1H). Therefore, Arg deprivation and inhibition of hypusination impact c-Myc protein levels in activated T cells.

We found that in activated T cells in which proliferation was blocked by Rosa-Cre-ERT2-mediated ablation of DHPS or GC7-mediated DHPS inhibition, protein levels of the canonical pro-proliferative c-Myc isoform (c-Myc 2) decreased by 50%. Strikingly, DHPS deficiency or GC7 treatment had no detrimental effect on T cell activation-induced increase in c-Myc mRNA levels (Fig. 1I, Sup. Fig. 1G, J), indicating that observed drop in c-Myc protein levels occurs due to reduced translation (potentially mediated by hypusination) rather than transcription. Similarly, over-night incubation of Jurkat T cells in low-Arg medium led to a decrease in hypusination and c-Myc 2 levels (Sup. Fig. 1K). In Jurkat T cells transient, ectopic expression of the short/pro-proliferative, canonical c-Myc isoform 2 (using a construct lacking the 5’ UTR) resulted in relative resistance to cytostasis induced by Arg-deprivation (Fig. 1J).

To test if inhibition of hypusination and decreased c-Myc levels play a decisive role in cytostasis under conditions of Arg deprivation, Jurkat T cells were transfected with hypusinated or non-hypusinated versions of eIF5A protein and transferred for a short time (4hr) to Arg-depleted medium^29^. Transfection with hypusinated eIF5A protein increased cell cycle progression under conditions of Arg deprivation (Fig. 1K, Sup. Fig. 1L). Moreover, short-term transfection with hypusinated eIF5A protein restored c-Myc 2 protein levels (Fig. 1L). Thus, depletion of Arg from the extracellular milieu of proliferating T cells results in reduced hypusination and a subsequent decrease in c-Myc levels, which contribute to a cell cycle block.

### CD4 Cre-mediated αβ T cell-specific ablation of DHPS results in inflammatory bowel disease associated with impaired proliferation and pathological expansion of activated WT “escapees.”

Using a murine model of pan T cell-specific CD4-Cre-mediated ablation of DHPS (CD4-Cre^+^ *Dhps*^f/f^), we previously described the development of inflammatory bowel disease (IBD) ^14^ (Sup. Fig 2A). This was tied to the observation that hypusination deficiency skewed CD4 T cells differentiation towards a pro-inflammatory T_H_1/T_h_17 (IFNγ/IL-17 producing) phenotype ^14^. Here, we interrogated this disease in the context of hypusination requirements for the proliferation of activated T cells. CD4-Cre^+^ *Dhps*^f/f^ animals presented with rectal prolapse, splenomegaly and lymphadenopathy of inguinal (ingLN) and mesenteric (mesLN) lymph nodes (Sup. Fig. 2B). Populations of neutrophils, macrophages, and B cells increased in spleens, ingLN, and mesLN (Sup. Fig 2C) concomitantly with high serum levels of the pro-inflammatory cytokines G-CSF, MKC, IP-10, IL-6, INFγ, and TNFα (Sup. Fig 2D). Histologic analysis demonstrated leukocyte and T cell infiltration in the small intestine, while in the colon and rectum inflammation-induced mucosal hyperplasia with neutrophilic and lymphoplasmatic infiltration into the lamina propria was evident (Fig. 2A,B, Sup. Table 1). Interestingly, CD4^+^ and CD8^+^ αβ T cells in the spleen, ingLN and mesLN significantly decreased in numbers (Sup. Fig. 2E), which was paralleled by small T cell zones in spleens (Fig. 2I). Using a loxP-STOP-loxP Cre EYFP reporter we were able to identify that, although CD4-Cre^+^ *Dhps*^f/f^ αβ T cells were generated in thymi at the expected frequency (Fig. 2C, KO YFP+), these T cells constituted only a small fraction of all CD4+ or CD8+ αβ T cells found in the periphery (Fig. 2D, Sup. Fig. 2F). Thus, we concluded that in CD4-Cre^+^ *Dhps*^f/f^ x loxP-STOP-loxP Cre EYFP mice, DHPS-ablated (KO YFP^+^) αβ T cells either did not survive and/or proliferate in the periphery, and most of the T cells found are expanding WT “escapees” (annotated in figures as WT YFP-). Furthermore, phenotypic analyses of the peripheral T cells indicated that *Dhps*-deletion escapees (WT YFP-) were activated, expressing higher levels of PD1 and CD44 and lower levels of CD62L (Figs. 2E, F). These also exhibited high secretion of IFNγ and IL-17 upon re-stimulation (Fig. 2G). Despite these phenotypic differences, both DHPS-ablated T cells (KO YFP+), and *Dhps*-deletion escapees (WT YFP-) were similarly susceptible to activation-induced cell death (Fig. 2H). Importantly, consistent with the Rosa-Cre^ERT^ *Dhps*^f/f^ T cells *in vitro* (Fig. 1G, Sup. Fig 1H), we found that CD4+ or CD8+ αβ DHPS-deficient T cells isolated from CD4-Cre^+^ *Dhps*^f/f^ animals were severely limited in proliferation.

**Figure 2.**
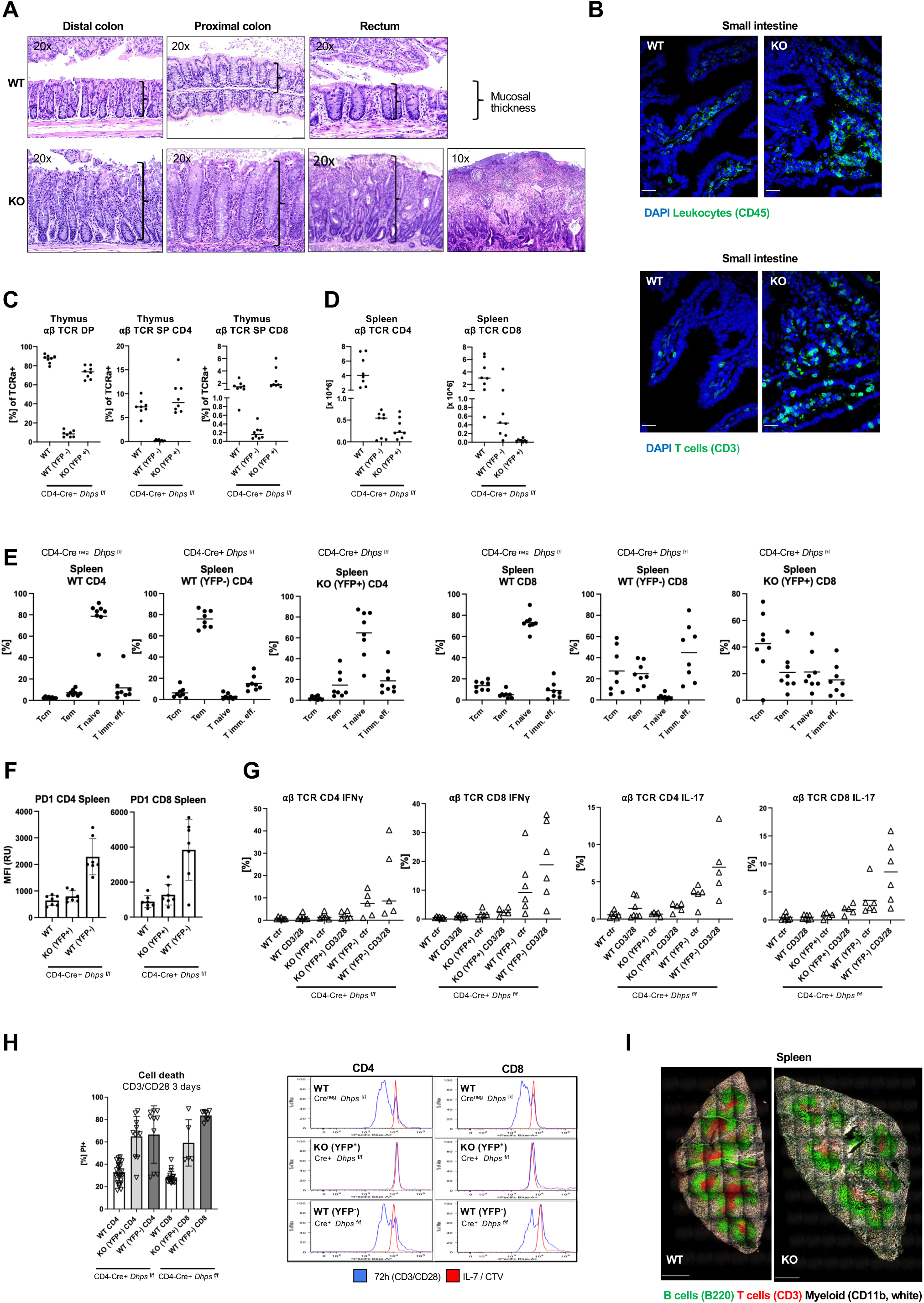
IBD in CD4-Cre DHPS KO mice is associated with impaired proliferation of KO αβ T cells and expansion of activated WT αβ ‘escapees’. **A**,**B**, Percentage and cell numbers of T cells from WT animals (WT, CD4-Cre^neg^ *Dhps* ^f/f^ loxP-STOP-loxP Cre EYFP), or KO animals (CD4-Cre^+^ *Dhps* ^f/f^ loxP-STOP-loxP Cre EYFP): DHPS KO T cells (KO YFP+ or KO) and WT escapees (WT YFP-or WT(KO)) in thymi (**A**) and spleens (**B**). **C**, Pathological infiltration of T cells (upper left panel) or leukocytes in small intestine (upper right panel) and rectum (lower panel); rectal hyperplasia is also shown. **D**, Inflammation-induced mucosal hyperplasia in colon and rectum. **E**, **F**, CD4 and CD8 αβ T cell activation status according to CD44/CD62L (**E,** Tcm – CD44 high/CD62L high; Tem – CD44 high/CD62L low; T naïve – CD44 low/CD62 high; T immediate effectors – CD44 low/CD62L low) or PD-1 (**F**) surface staining (WT – T cells from WT mice; KO – KO T cells; WT (KO) – WT escapees from KO mice). **G**, Intracellular staining for INFγ or IL-17 of over-night CD3/CD28-stimulated αβ T cells. **H**, αβ T cells from IBD-afflicted mice were sorted (+/− YFP) and activated by plate-bound CD3/CD28 for 3 days and cell proliferation (right panel, CTV staining) or death (left panel, propidium iodide (PI) exclusion) were measured, IL7-treated, non-proliferating cells shown as control.

### Expansion of pro-inflammatory γδ T cells constitutes epiphenomenon exacerbating IBD development in CD4-Cre^+^ *Dhps*^f/f^ mice

While phenotyping T cell populations in IBD-affected CD4-Cre^+^ *Dhps*^f/f^ x loxP-STOP-loxP Cre EYFP reporter mice, it became evident that the observed pathology is strongly associated with an unusual expansion of γδ T cells, with high frequencies and numbers of CD8^+^ or CD4^−^, CD8^−^ (double negative, DN) γδ T cells in the spleen, ingLN, and mesLN (Fig. 3A), while numbers of DN αβ T cells remained the same (Sup. Fig 3A). The vast majority of these γδ T cells was found to be YFP^neg^ (Sup. Fig. 3B). Generation of γδ T cells was clearly augmented even in the thymi of CD4-Cre^+^ *Dhps*^f/f^ animals (Sup. Fig. 3C). It was also apparent that γδ T cells constituted a major proportion of intraepithelial T lymphocytes in the small intestines and colons of the CD4-Cre^+^ *Dhps*^f/f^ animals (Fig 3B, Sup. Fig. 3D) with CD8 single positive γδ T cells being the most prevalent sub-type (Fig. 3B, C).

**Figure 3.**
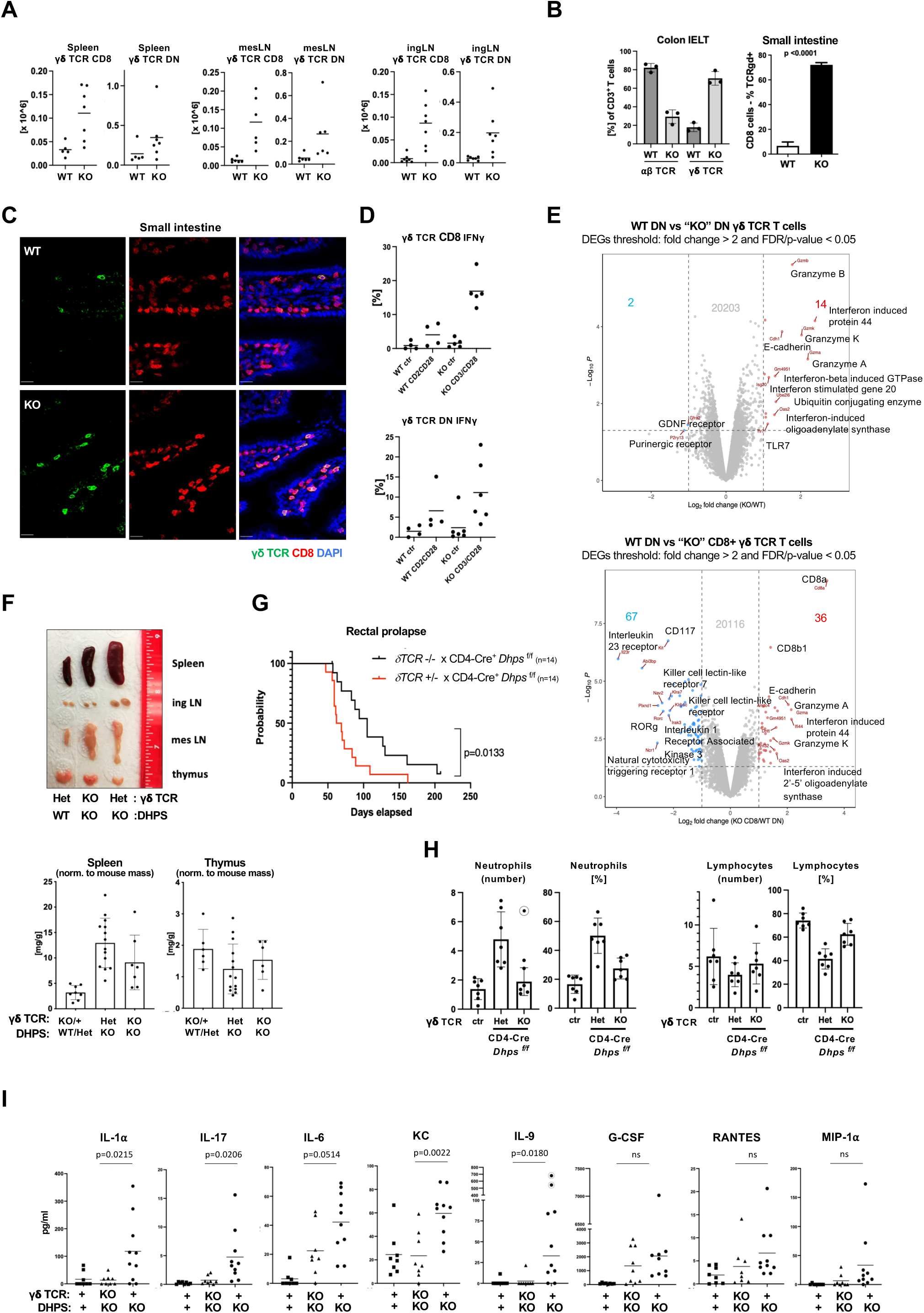
Expansion of pro-inflammatory γδ T cells exacerbates IBD development in CD4-Cre DHPS KO mice. **A**, Percentage and cell numbers of γδ T cells in spleens, mesenteric or inguinal lymph nodes of IBD-afflicted KO mice (note: KO – indicates CD4-Cre DHPS KO mice not DHPS KO γδ T cells). **B**, Proportion of γδ T cells in colon intraepithelial T cells (upper panel), proportion of γδ T cells in CD8+ T cells of small intestine (lower panel). **C**, CD8^+^ and γδ^+^ T cells in small intestine in WT and DHPS KO mice. **D**, Intracellular content of IFNγ and IL-17 in γδ T cells upon 24 h stimulation with CD3/CD28. **E**, Differentially expressed genes (DEGs) between DN γδ T cells from healthy WT mice (WT) and DN (upper panel) or CD8+ (lower panel) γδ T cells from diseased CD4-Cre DHPS KO mice (KO). **F**, Images and mass (normalized to body mass of animals) of organs of control mice (*δTCR* ^+/+^ or *δTCR*^−/−^ x CD4-Cre^neg^ *Dhps* ^f/f^), mice deficient in γδ and DHPS (*δTCR* −/− x CD4-Cre^+^ *Dhps* ^f/f^) and mice deficient in DHPS only (*δTCR* +/− x CD4-Cre^+^ *Dhps* ^f/f^). **G**, Rectal prolapse incidence rate (observation of developing rectal prolapse; *δTCR* +/− n=14, *δTCR* −/− n=14); Log-rank (Mantel-Cox) test *p*=0.0192; Gahan-Breslow-Wilcoxon test *p*=0.0133). **H** and **I**, Cell counts and percentage (**H**) and cytokine concentrations (**I**) in blood of diseased and sacrificed animals (rectal prolapse, gr 2-3); one-way ANOVA multiple comparison test; circled values - outliers, Grubb’s test (alpha=0.05), H, IQR test, I.

Interestingly, γδ T cells isolated from peripheral immune organs of CD4-Cre^+^ *Dhps*^f/f^ animals were found to produce IFNγ (Fig. 3D) ^30^. Expression profiling revealed that γδ T cells of CD8^+^ or DN sub-types significantly differ from γδ T cells found in WT animals, and they exhibited upregulated inflammation-associated genes such as granzymes (*Gzmb, Gzmk, Gzma*), interferon-induced genes (*Oas2, Isg20, Gm4951, Ifi44*), TLR7, and E-cadherin (Fig 3E, Sub. Fig. 4A, B). According to the GSEA of cancer hallmark gene sets, major pathways upregulated by the DN γδ T cells from CD4-Cre^+^ *Dhps*^f/f^ mice reflected inflammation and expansion, *e.g.* Myc targets, oxidative phosphorylation, INFα response, INFγ response, mTORC1 signaling, IL-2, STAT5 signaling, E2F targets, protein secretion, G2M checkpoint, and TNFα signaling (Sub. Fig. 4C). Comparison of gene expression profiles between CD8^+^ and DN γδ T cells from CD4-Cre^+^ *Dhps*^f/f^ and WT mice revealed that CD8 γδ T cells upregulated Myc target genes and oxidative phosphorylation genes, possibly indicating higher proliferation of CD8^+^ γδ T cells (Sub. Fig. 4D). Thus, gene expression analysis showed that γδ T cells are likely the pathogenic population in this model.

**Figure 4.**
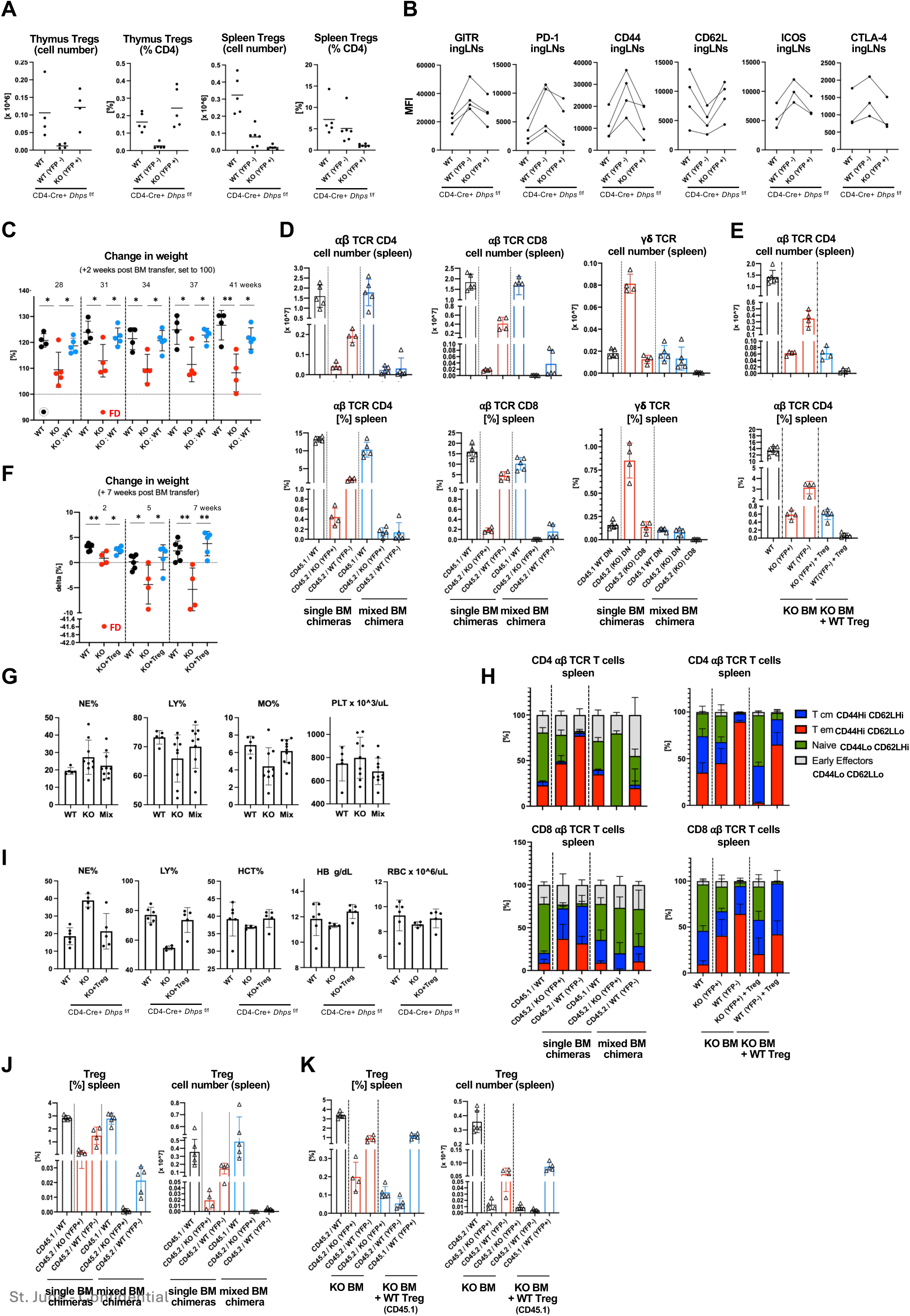
Pan-T cell KO of DHPS results in impairment of Treg. **A, B**, Treg from WT mice (CD4-Cre^neg^ *Dhps* ^f/f^ loxP-STOP-loxP Cre EYFP, WT), or KO mice CD4-Cre^+^ *Dhps* ^f/f^ loxP-STOP-loxP Cre EYFP: DHPS KO (KO YFP+) and *Dhps*-deletion escapees (WT YFP-). **A**, Number and percentage of Treg in thymi and spleens. **B**, Surface expression of activation markers on inguinal lymph node Treg. **C**, Normalized body mass of Rag1 KO BM chimeras (single BM chimeras: WT (CD45.1) or CD4-Cre KO (CD4-Cre^+^ *Dhps* ^f/f^ loxP-STOP-loxP Cre EYFP CD45.2) and mixed BM chimera of WT:KO 1:1; change of average body weight (set to 100 for animals recorded 2 weeks after BM transfer); FD – mouse found dead; one-way ANOVA multiple comparison test * p<0.05, **p<0.01; circled value – outlier. For single BM WT chimera one animal excluded from the graph acc. to Grubbs’ outlier test (alpha 0.05) due to initial unusually low body mass of BM recipient. **D**, **E**, Cell number and percentage of CD4 or CD8 αβ T cells and γδ T cells in spleens of Rag1 KO BM chimera mice (10 months after BM transfer, **D**) or upon transfer of functional Treg (7 weeks, **E**). **F**, Change in animal weight (as compared to the weights of 7 months BM-transferred animals) upon transfer of functional T reg (YFP+ CD45.1). FD – mouse found dead. **G**, Percentage of monocytes (MO), neutrophils (NE), lymphocytes (LY) or number of platelets (PLT) in blood of BM-transferred Rag1 KO animals (2 experiments combined. 8 or 10 months after BM transfer; WT or KO – single BM chimeras; “Mix” – mixed WT:KO chimeras). **H**, Percentage of CD4 or CD8 T cm (CD44 high, CD62L high), T em (CD44 high, CD62L low), T naïve (CD44 low, CD62L high) and early effector T cells (CD44 low, CD62L low) in Rag1 KO BM chimera mice 10 months after BM transfer (left panel) or 7 weeks after transfer of functional T regs (right panel). **I**, Neutrophils [%], lymphocytes [%], hematocrit [HCT %], hemoglobin [g/dL] or RBC number in Rag1 KO BM chimera mice 7 weeks after Treg transfer. **J**, Treg numbers and percentage in Rag1 KO BM chimera mice: 10 months after BM transfer (**J**) and 7 weeks after transfer of functional Treg (**K**).

To determine whether expanding γδ T cells contribute to the development of the disease phenotype in CD4-Cre^+^ *Dhps*^f/f^ mice, we applied a murine model of combined CD4 Cre-mediated DHPS deficiency with constitutive ablation of δ TCR chain (*Tcrd*^−/−^; resulting in a lack of mature γδ T cells). The incidence of rectal prolapse development was significantly delayed from 65.5 to 105 days (Fig. 3G; note that the observed discrepancy between the data reported for CD4-Cre^+^ *Dhps*^f/f^ animals in Fig. 2A, and the one depicted here for CD4-Cre^+^ *Dhps*^f/f^ x *Tcrd*^+/−^ was caused by technical conditions of animal maintenance explained in the Material and Methods section). Although ablation of γδ T cells did not influence weight loss of animals (Sup. Fig 3E), there was a marked trend towards reduced splenomegaly, lymphadenopathy, and inflammation-induced thymic involution in animals lacking γδ T cells (Fig. 3F, Sup. Fig. 3E). The partial prevention of the disease was also evident in blood parameters such as decreased neutrophilia and lymphopenia (Fig. 3H, Sup. Fig. 3F) and decreased accumulation of pro-inflammatory cytokines such as G-CSF, IL-1α, IL-17, IL-6, RANTES, KC, IL-9, IL-2, and MIP-1α (Fig. 3I). Interestingly, levels of the T cell-derived inflammatory cytokines INFγ, IP-10, and TNFα were unchanged (Sub. Fig. 3G). Overall, these results demonstrate that the IBD developing in CD4-Cre^+^ *Dhps*^f/f^ animals is exacerbated by expansion of pro-inflammatory γδ T cells in the gut and periphery.

### Pan-T cell ablation of DHPS results in impairment of regulatory T cell function

IBD is often associated with a failed control of Treg over immune responses to antigens of intestinal origin ^31^. For example, Treg-mediated ability to control IBD (induced by transfer of naïve CD4 T cells to a T cell-deficient host) constitutes a common model for testing Treg suppressive function ^32^. In our model, YFP expression indicated that DHPS-deficient Treg were generated, accounting for nearly all Treg in thymi of CD4-Cre^+^ *Dhps*^f/f^ x loxP-STOP-loxP Cre EYFP reporter animals (Fig. 4A). DHPS-deficient Treg (KO, YFP^+^) in the periphery, however, were a minority of the population where YFP^−^ Treg escapees were mostly observed (Fig. 4A, Sup. Fig. 5A). Phenotyping of peripheral Treg revealed that, as expected, YFP^−^ Treg escapees (WT YFP-) upregulated activation markers (GITR, CD44, CD62L, PD-1, CTLA-4, ICOS) (Fig. 4B, Sup. Fig. 5B). In line with data shown in Fig. 2E, YFP^+^ DHPS-ablated Treg did not up-regulate activation markers (Fig. 4B, Sup. Fig. 5B), suggesting an impairment of suppressive function.

**Figure 5.**
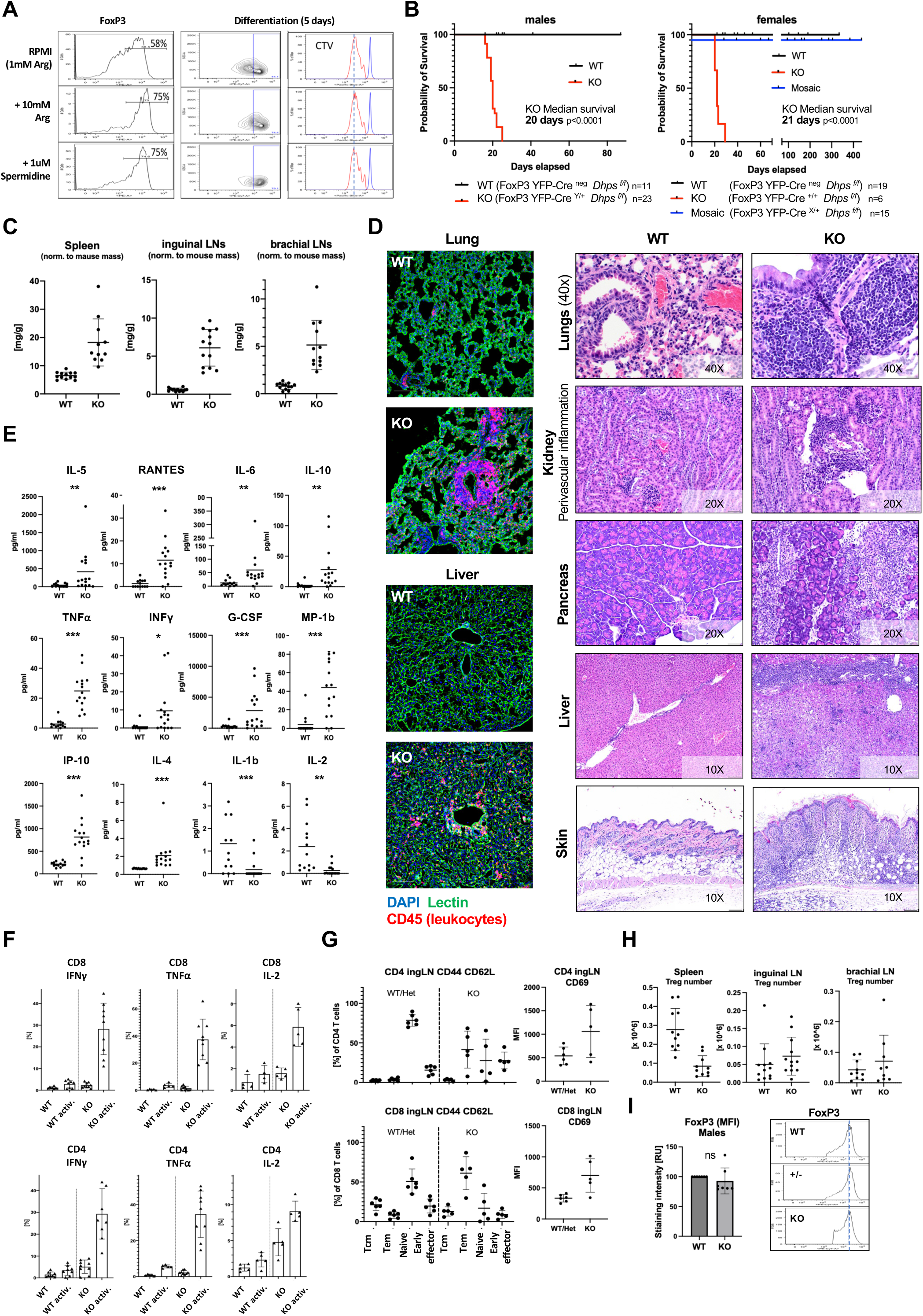
Lack of hypusination leads to deficiency in suppressive function of natural Treg (FoxP3-Cre-YFP ^Tg+/Tg+^ *Dhps* ^f/f^ females or FoxP3-Cre-YFP ^Tg+/Y^ *Dhps* ^f/f^ males). **F.** A, iTreg generation (FoxP^+^) and proliferation (Cell Trace Violet) in a presence of 1mM Arg, excessive Arg (10 mM) or spermidine (1 μM). **B**, Survival of Treg-specific FoxP3-Cre-YFP DHPS KO mice (FoxP3-Cre-YFP ^Tg+/Tg+^ *Dhps* ^f/f^ females or FoxP3-Cre-YFP ^Tg+/Y^ *Dhps* ^f/f^ males), mosaic (FoxP3-Cre-YFP ^Tg+/X^ *Dhps* ^f/f^ females) or WT mice (FoxP3-Cre-YFP ^neg^ *Dhps* ^f/f^); Log-rank (Mantel-Cox) test *p*<0.0001; Gahan-Breslow-Wilcoxon test *p*<0.0001. **C**, Organs of WT and inflammation-afflicted FoxP3-Cre-YFP DHPS KO mice (normalized to body weight). **D**, Multiorgan inflammation of FoxP3-Cre-YFP DHPS KO mice: immunofluorescent (left panel) or H&E (right panel) stainings. **E**-**G**, Treg-specific DHPS KO and WT mice: serum cytokine levels (**E**), intracellular staining of IFNγ, TNFα, IL-2 of CD3/CD28 over-night activated CD4 or CD8 αβ T cells (**F**) and surface expression of activation markers CD44 / CD62L [percentage of CD4 or CD8 T cm (CD44 high, CD62L high), T em (CD44 high, CD62L low), T naïve (CD44 low, CD62L high) and early effector T cells (CD44 low, CD62L low) and CD69 (MFI) (**G**). **H**, **I**, Number of Treg in lymphoid organs (**H**), FoxP3 protein levels (intracellular staining) of WT and Treg-specific diseased DHPS KO mice (**I**). Two-sided, two-tailed unpaired Student’s *t*-test * p<0.05, **p<0.01, ***p<0.001.

We then employed chimeric models with bone marrow (BM) transfer to test if a deficiency in Treg suppressive function contributes to disease development in CD4-Cre^+^ *Dhps*^f/f^ mice. Bone marrow of CD4-Cre^+^ *Dhps*^f/f^, loxP-STOP-loxP Cre EYFP, CD45.2 or WT CD45.1 animals was transferred to irradiated Rag2^−/−^ mice to generate single BM chimeras, WT CD45.1 (WT), CD4-Cre^+^ *Dhps*^f/f^ CD45.2 (KO), or mixed BM WT CD45.1 : CD4-Cre^+^ *Dhps*^f/f^ CD45.2 (WT:KO) chimeras with a 1:1 ratio. Weight, blood parameters, and rectal prolapse development were monitored in recipient animals for 8 months (1^st^ experiment, Sup. Fig. 5C) or 11 months (2^nd^ experiment, Fig. 4C). While WT CD45.1 (WT) BM or WT CD45.1 : CD4-Cre^+^ *Dhps*^f/f^ CD45.2 (WT:KO) chimeric animals gained weight, the animals where single CD4-Cre^+^ *Dhps*^f/f^ CD45.2 (KO) BM was transferred lost weight or did not gain it. Recipients of CD4-Cre^+^ *Dhps*^f/f^ CD45.2 (KO) BM developed rectal prolapse after 7-8 moths (2 animals out of 5, 1^st^ experiment) or died (1 animal out of 5, 2^nd^ experiment). In contrast to WT CD45.1 : CD4-Cre^+^ *Dhps*^f/f^ CD45.2 (WT:KO) animals, the CD4-Cre^+^ *Dhps*^f/f^ CD45.2 (KO) BM chimeras developed anemia, lymphopenia, neutrophilia (Fig. 4G, Sup. Fig. 5D, E) and displayed elevated levels of the pro-inflammatory cytokine IP-10 in sera (Sup. Fig. 5F). Analysis of blood as well as end-point analysis of spleens revealed that in recipients of single CD4-Cre^+^ *Dhps*^f/f^ CD45.2 (KO) BM, T cell lymphopenia was accompanied by expansion of YFP- CD4 or CD8 αβ T cell escapees where *Dhps* gene was not deleted (WT YFP- CD45.2; Fig. 4D, Sup. 5G). The ratio of CD4^+^ to CD8^+^ αβ T cells in recipients of single CD4-Cre^+^ *Dhps*^f/f^ CD45.2 (KO) BM was skewed towards CD8^+^, indicative of a pro-inflammatory response. The *Dhps* deletion escapees (WT YFP- CD45.2) were activated, as assessed by CD25, CD44 and CD62L markers (Fig. 4H, Sup. Fig. 5H). In the case of CD4^+^ αβ T cells, most of the *Dhps* deletion escapees (WT YFP- CD45.2) were CD44 high/CD62L low. The DHPS-deficient (KO YFP+ CD45.2) αβ T cells were activated as well. Furthermore, the expansion of pro-inflammatory γδ CD45.2 T cells of DN and CD8^+^ phenotype was evident (Fig. 4D, Sup. Fig. 5G). All of these disease parameters were significantly ameliorated by the presence of WT CD45.1 cells in mixed BM chimeras of WT CD45.1 : CD4-Cre^+^ *Dhps*^f/f^ CD45.2 (WT:KO) (Fig. 4D, Sup. 5G). The Treg population in single CD4-Cre^+^ *Dhps*^f/f^ CD45.2 (KO) BM chimeras underwent similar changes, *i.e.* DHPS-deficient (KO YFP+ CD45.2) T regs were dominated by Treg *Dhps* deletion escapees (WT YFP- CD45.2, Fig. 4J, Sup. Fig. 5I). Strikingly, in WT CD45.1 : CD4-Cre^+^ *Dhps*^f/f^ CD45.2 (WT:KO) mixed BM chimeras the expansion of Treg *Dhps* deletion escapees (WT YFP- CD45.2) did not occur, and *Dhps*^f/f^ CD45.2 (YFP^+^ KO) Treg were not generated. Thus, in mixed BM chimeras potential inflammation induced by conventional T cells (Tcon) developing from CD4-Cre^+^ *Dhps*^f/f^ CD45.2 BM was controlled entirely by Tregs generated from the CD45.1 WT BM counterpart. In conclusion, in mixed WT CD45.1 : CD4-Cre^+^ *Dhps*^f/f^ CD45.2 (WT:KO) BM chimeras, expansion of CD4-Cre^neg^ *Dhps*^f/f^ YFP^−^ CD45.2 αβ T cell escapees and pro-inflammatory CD45.2 γδ T cells as well as activation of DHPS-deficient (CD4-Cre^+^ *Dhps*^f/f^ YFP^+^ CD45.2) and escapee (CD4-Cre^neg^ *Dhps*^f/f^ YFP^−^ CD45.2) αβ T cells were controlled by WT BM-derived CD45.1 T reg cells. This observation strongly suggested that a major mechanism underling the inflammation induced by DHPS deficiency in T cells could be attributed to dysfunction of the DHPS-ablated T reg.

In order to test this hypothesis, we generated CD4-Cre DHPS WT (CD4-Cre^neg^ *Dhps*^f/f^, loxP-STOP-loxP Cre EYFP, CD45.2) or KO (CD4-Cre^+^ *Dhps*^f/f^, loxP-STOP-loxP Cre EYFP, CD45.2) single BM chimeric mice. Subsequently, healthy and functional *Dhps* ^+/−^ YFP^+^ CD45.1 Treg (FoxP3 YFP-Cre^+/wt^ *Dhps^f/wt^* Het CD45.1) were transferred to the recipients of KO BM (CD4-Cre^+^ *Dhps*^f/f^, loxP-STOP-loxP Cre EYFP, CD45.2). Although the number of transferred YFP^+^ CD45.1 Treg found in the periphery was only about 30% of the number found in the WT BM chimeras (Fig. 4K), their presence prevented the weight loss (Fig. 4F), neutrophilia, lymphopenia and anemia of the recipients of KO BM (CD4-Cre^+^ *Dhps*^f/f^, loxP-STOP-loxP Cre EYFP, CD45.2) (Fig. 4I, Sup. Fig. 5J). Most importantly, transferred functional YFP^+^ CD45.1 Treg reversed the hyperactivation of DHPS-depleted (CD4-Cre^+^ *Dhps*^f/f^ YFP^+^ CD45.2) CD8+ and CD4+ αβ T cells (CD44, CD62L, PD-1 markers, Fig. 4H, Sup. Fig. 5K), as well as expansion of activated CD4+ αβ Tcon or Treg escapees (CD4-Cre^neg^ *Dhps*^f/f^ YFP^−^ CD45.2, Fig. 4E, K). Transfer of functional Treg cells inhibited activation and reverted population distribution of DHPS-ablated (KO YFP+ CD45.2) and *Dhps*-deletion escapees (WT, YFP- D45.2) αβ T cells as assessed by CD44/CD62L expression (Fig. 4H). The limited effect on the expansion of γδ T cells and peripheral DHPS-deficient CD8+ αβ T cells (CD4-Cre^+^ *Dhps*^f/f^ YFP^+^ CD45.2) might be associated with low numbers of functional Treg persisting in a periphery after transfer (Sup. Fig. 5L, M). These experiments suggest that Treg dysfunction is a major consequence of T cell-specific DHPS depletion.

### Lack of hypusination leads to a deficiency in natural Treg function

It has been demonstrated that spermidine promotes mature T cell differentiation to Treg (inducible Treg, iTreg)^33^. To test whether this observation depends on the Arg/hypusination metabolic axis, we first asked if an excess of extracellular Arg has effects similar to spermidine addition on iTreg generation. A high concentration of extracellular Arg, like spermidine, upregulated FoxP3 expression without enhancing the proliferation rate (Fig 5A). Importantly, in the case of iTreg generation, polyamine metabolism substituted for Arg when Arg availability was limited (Sup. Fig. 6A). The total number of iTreg was increased when naive CD4 T cells were activated and differentiated in Arg-deficient medium supplemented with putrescine and DFMO as compared to iTreg generated in Arg-deficient medium alone. In addition, putrescine/DFMO supplementation also partially restored Arg iTreg activation markers under conditions of Arg deprivation (Sup. Fig. 6A).

**Figure 6.**
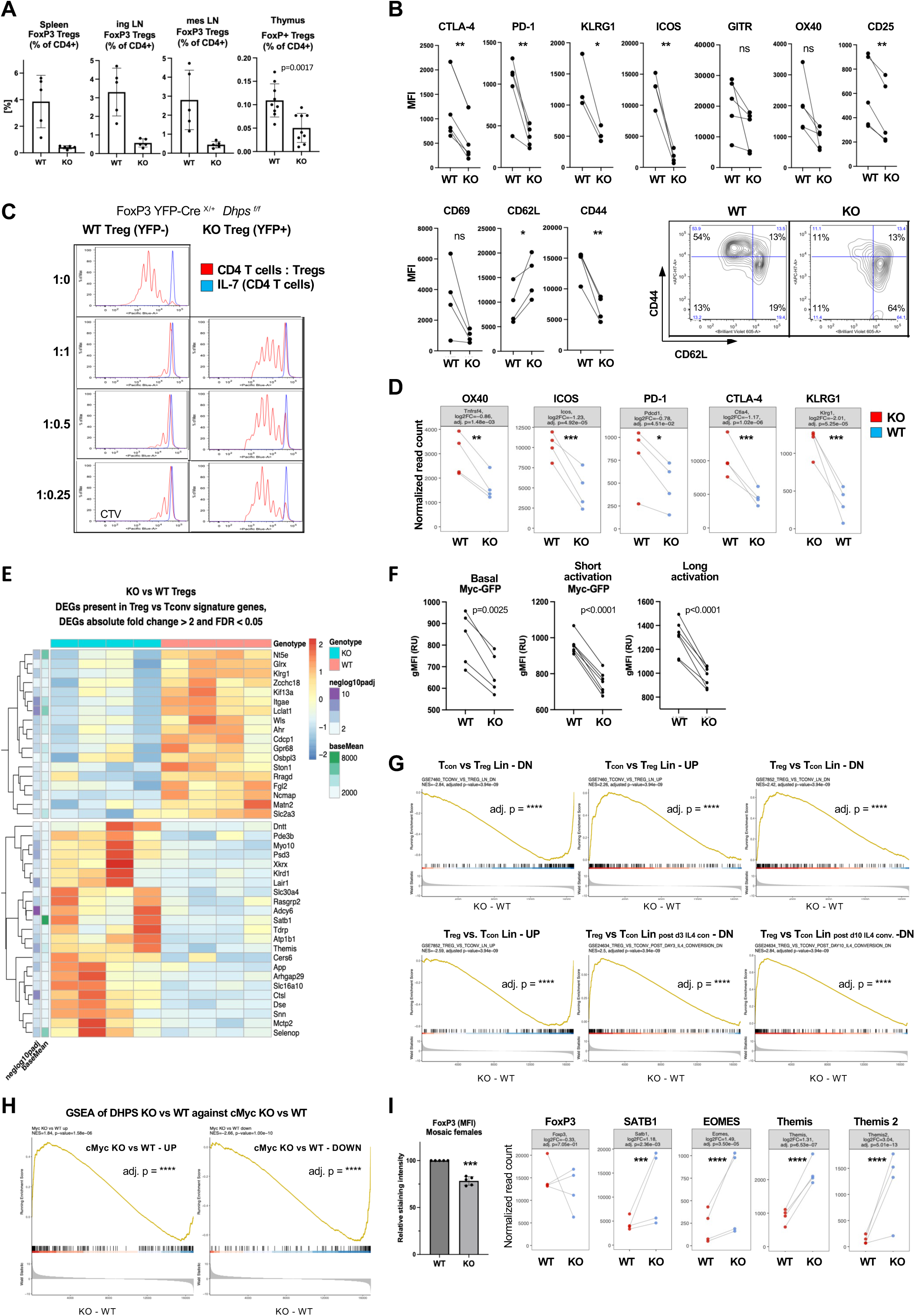
Impaired differentiation of DHPS KO natural T regs (nTreg) of Treg-specific DHPS WT (YFP^−^) / KO (YFP^+^) mosaic mice (FoxP3-Cre-YFP ^Tg+/X^ *Dhps* ^f/f^ females). **A**, Proportion of nTreg in lymphoid organs of mosaic mice. **B**, Surface staining of activation markers of WT (YFP^−^) and KO (YFP^+^) nTreg from mosaic mice. **C**, Impaired ability of KO nTreg (YFP^+^) of mosaic mice to suppress proliferation of activated naïve WT CD4 T cells (red – proliferation of activated, naïve CD4 WT T cells (CTV); blue – IL-7 treated, non-activated naïve CD4 WT T cells; left side – proportion of naïve CD4 T cells: WT or KO Treg). **D**, Gene expression levels (RNAseq) of activation markers of WT (YFP^−^) and KO (YFP^+^) nTreg from mosaic mice. Two-sided, two-tailed paired Student’s t-test * p<0.05, **p<0.01, ***p<0.001 (B, D). **E**, Heat map of differentially expressed genes (DEGs) KO (YFP^+^) vs WT (YFP^−^) present in Treg vs Tconv gene expression signatures. **F**, Spectral flow cytometry-assessed protein levels of EGFP-Myc (gMFI) in WT (YFP^−^) and KO (YFP^+^) peripheral nTreg cells isolated from FoxP3-Cre-YFP ^Tg+/X^ Dhps ^f/f^ x EGFP-Myc ^Tg+^ mosaic females at basal, non-activated state and after short term (3-4h) or long-term (o/n) activation (CD3/CD28, IL-2 500U/ml). **G**, GSEA of KO (YFP^+^) vs. WT (YFP^−^) peripheral nTreg of Treg vs Tcon gene expression signatures. **H**, Protein (FoxP3 intracellular staining) and gene expression levels (RNAseq) of differentiation factors in peripheral WT (YFP^−^) and KO (YFP^+^) nTreg from mosaic mice. **I**, GSEA of DHPS KO DHPS (YFP^+^) vs WT (YFP^−^) of peripheral nTreg from mosaic mice against Treg c-Myc KO vs WT from Treg-specific c-Myc KO mice ^21^.

To formally test whether hypusination plays a key role for Treg function, we generated FoxP3 YFP-Cre *Dhps ^f/f^* mice, which express a YFP-Cre fusion protein (Tg+) under control of the *FoxP3* promoter ^34^. Since the *FoxP3* locus is on the X chromosome, the phenotype manifested in all the males (Y/Tg^+^) and females of Tg^+^/Tg^+^ genotype. These mice succumbed to classical symptoms associated with Treg dysfunction (a “scurfy” phenotype) and died around 20 days after birth. (Fig. 5B). The females of the Tg^+^/Tg^−^ genotype, however, were perfectly healthy and viable due to a mosaic composition consisting of DHPS-sufficient (Tg^−^ YFP^−^) and deficient (Tg^+^ YFP^+^) Treg.

The mortality of FoxP3 YFP-Cre *Dhps ^f/f^* mice is a result of generalized, acute inflammation due to T cell-mediated autoimmunity, tissue infiltration, and damage (Sup. Table 2). Inflammation manifested in decreased body mass, rough skin, hair loss, abnormal eyes, and small, underdeveloped ears (Sup. Fig. 6B). The animals presented with splenomegaly, general, pronounced lymphadenopathy and involuted thymi (Fig. 5C, Sup. Fig. 6B, C). Histological examination of tissues revealed immune cell infiltration and inflammation-induced damage in all tissues examined *e.g*. the skin, skeletal muscle, lungs, thyroid glands, liver, kidney, small intestine, colon, cecum, esophagus, stomach, adrenal glands, pancreas, joints, adipose tissue, eyes and ears as demonstrated by H&E or immunofluorescent staining (Fig. 5D, Sup. Table 2, Sup. Fig. 6D). Involuted thymi, a classical sign of inflammatory cytokine-induced stress, were depleted of CD4^+^ CD8^+^ (double-positive, DP) cells, reflecting rapid conventional T cell expansion in thymi and periphery (Sup. Fig. 6E, F). Accordingly, measurement of inflammatory cytokines indicated a “cytokine storm,” with significantly elevated levels of TNFα, IFNγ, G-CSF, MIP-1β, IP-10, IL-4 IL-5, IL-6, IL-10, and RANTES (Fig. 5E). IL-2 concentrations were decreased, possibly due to a high consumption by activated T cells. There was a significant increase in the number of leukocytes including lymphocytes, monocytes, neutrophiles, eosinophils and basophils in blood (Sup. Fig. 7B) with concomitant inflammation-induced anemia (low RBC, hemoglobin, reticulocyte number and high RDW index, (Sup. Fig. 7C)). Immune phenotyping revealed increased numbers of T cells and macrophages in spleens and LNs, while B cell numbers were decreased in spleens but increased in LNs (Sup. Fig. 7A). CD8^+^ and CD4^+^ T cells were activated (Fig. 5G) and produced high levels of inflammatory cytokines TNFα, IFNγ, and IL-2 (Fig. 5F, Sup. Fig 7D). Interestingly, although absolute numbers of Treg in inflamed spleens decreased (Fig. 5H), Treg numbers were equivalent in inguinal or brachial LNs from WT and KO mice (Fig. 5H) as well as proportion of Treg generated in thymi of KO animals was higher than in WT thymi (Sup. Fig. 6E), indicating that FoxP3 expression-induced hypusination deficiency does not disrupt the Treg ability to differentiate. The Treg found in affected FoxP3 YFP-Cre ^+/Y^ *Dhps ^f/f^* males or FoxP3 YFP-Cre ^+/+^ *Dhps ^f/f^* females (YFP^+^) appeared activated, as expected (Sup. Fig. 8B). The levels of FoxP3 protein as assessed by intracellular staining were marginally decreased in KO animals (Fig. 5I). These Treg were capable of suppressing proliferation of naïve CD4 T cells (Sup. Fig. 8A). Significantly lower protein levels of the transcription factor Helios indicated that DHPS-deficient Treg of sick DHPS KO males or females were largely of iTreg origin (Sup. Fig. 8C). To determine if DHPS deficiency influences functionality of iTreg, we generated iTreg *in vitro* from naïve CD4+ T cells of FoxP3 YFP-Cre^+/X^ *Dhps ^f/f^* mosaic females. FoxP3 YFP-Cre^+^ DHPS-deficient iTreg (YFP^+^) suppressed proliferation of CD4^+^ T cells and displayed no change in surface expression of activation markers when compared with WT iTreg counterparts (FoxP3 YFP-Cre^neg^, YFP-) (Sup. Fig. 8D,E). Thus, *FoxP3*-dependent ablation of DHPS has no detrimental effect on the differentiation and suppressive function of iTreg.

The DHPS KO FoxP3 YFP-Cre ^+/Y^ or ^+/+^ *Dhps ^f/f^* animals presented with the “scurfy” phenotype that is typical for natural Treg (nTreg) dysfunction. Therefore, we investigated the phenotype of nTreg in healthy, mosaic FoxP3 YFP-Cre ^+/X^ *Dhps ^f/f^* CD45.2 females with no residual inflammation-induced T cell differentiation towards iTreg (peripheral Treg, pTreg). Immunophenotyping of all Treg activation markers revealed impaired activation of peripheral DHPS-deficient (Tg+ YFP+) nTreg when compared with DHPS-sufficient (Tg- YFP-) counterparts isolated from the same mosaic mouse (Fig. 6B, Sup. Fig. 9B). The DHPS-ablated nTreg (Tg+ YFP+, Sup. Fig. 9G) proliferated less than WT (Tg- YFP-) counterparts after *in vitro* activation (Sup Fig. 9E), and most importantly, were severely impaired in their ability to suppress proliferation of naïve CD4 T cells (Fig. 6C). RNAseq and intracellular staining showed no decrease in *FoxP3* transcript and only a marginal decrease in FoxP3 protein levels (Fig. 6G). Importantly, down-regulation of activation markers was evident at the mRNA level for Treg-associated genes such as *Icos*, *Ctla4*, *Pdcd1* (PD-1), *Klrg1*, *Tnfrsf18* (GITR), *Tnfrsf4* (OX40), *Il7r* (CD127) and *Cxcr3* (Fig. 7D, Sup. Fig. 9D).

### Hypusination deficiency leads to the disturbed differentiation of nTreg

The defects observed in DHPS-deficient nTreg (Tg+ YFP+) isolated from mosaic FoxP3 YFP-Cre ^+/X^ *Dhps ^f/f^* mice closely resembled the ones reported for c-Myc-deficient Treg of Foxp3 Cre *Myc*^f/f^ mice, *i.e.,* impaired activation, proliferation and suppression^21^. Correspondingly, c-Myc deficiency in Treg resulted in a general autoimmune “scurfy” phenotype and premature death of animals^21^. We observed that DHPS deficiency or inhibition in activated T cells led to lower levels of the canonical, pro-proliferative c-Myc-2 isoform and impaired proliferation (Fig. 1I). Expression profiling of peripheral DHPS-ablated (Tg^+^ YFP^+^) and non-ablated (Tg^−^ YFP^−^) nTreg isolated from LNs and spleens of mosaic female FoxP3 YFP-Cre^+/X^ *Dhps ^f/f^* mice showed no difference in c-Myc gene expression (Sup. Fig. 9F). Nevertheless, we compared RNAseq expression profiles of peripheral unablated (Tg- YFP-) and DHPS-ablated (Tg^+^ YFP^+^) nTreg, with the previously reported expression profile of c-Myc-deficient Treg ^21^ (Fig. 6H). Although peripheral DHPS-deficient nTreg of mosaic, healthy mice expressed normal levels of c-Myc mRNA (RNAseq, Sup. Fig. 9F), their gene expression pattern was almost identical with that reported for c-Myc-deficient Treg ^21^ (Fig. 6H). Notably, almost all transcripts down-regulated in c-Myc-deficient Treg were also downregulated in DHPS-deficient nTreg (adj. p=1 x 10^11^), and the majority of transcripts upregulated in c-Myc-deficient Treg were also correspondingly up-regulated in DHPS-deficient nTreg (adj. p= 1.58 x 10^−7^). Most importantly, although a low number of DHPS-ablated (Tg^+^ YFP^+^) nTreg in mosaic FoxP3 YFP-Cre ^+/X^ *Dhps ^f/f^* mice precluded application of Western blotting it was possible to assess c-Myc levels by spectral flow cytometry, which allows for differentiation between YFP and EGFP fluorescence signals (Sup. Fig. 10D). Thus, nTreg of FoxP3 YFP-Cre ^+/X^ *Dhps ^f/f^* x EGFP-cMyc ^Tg+^ mosaic mice displayed lower levels of c-Myc protein in DHPS-deficient (Tg^+^ YFP+) vs. DHPS-sufficient (Tg^+^ YFP-) counterparts at not-activated state (basal) or upon short- and long-term activation (Fig. 7E, Sup. Fig 10D). This is in line with impaired proliferation and activation of DHPS-ablated nTreg as well as impaired ability to suppress naïve CD4 T cells (Fig. 6B-D, Sup. Fig. 9B-E), indicating that DHPS-deficient nTreg from mosaic mice are compromised for c-Myc function.

Contrary to the expected 1:1 ratio for the peripheral distribution of DHPS-sufficient (Tg^−^ YFP):DHPS-deficient (Tg^+^ YFP^+^) nTreg, the observed ratio in peripheral immune organs of FoxP3 YFP^−^Cre ^+/X^ *Dhps ^f/f^* mosaic females was approximately 9:1 (Fig. 6A, Sup. Fig. 9A). In thymi, the YFP^−^ to YFP+ nTreg ratio was 2:1, suggesting not only peripheral loss or proliferation defects but also impaired development of DHPS-deficient nTreg. Indeed, RNAseq expression profiling of peripheral DHPS-deficient (YFP^+^) nTreg from mosaic mice implied an undifferentiated state of these cells. Most of the differentially expressed genes (DEGs) of DHPS-deficient Treg were upregulated (618 up / 312 down in YFP^+^ vs YFP^−^ Treg), and many of them encoded proteins characteristic of myeloid lineages (Sup. Fig. 10A). Importantly, KLRG1, a marker of terminal differentiation, was downregulated at protein and gene expression levels in the peripheral DHPS-deficient nTreg (Fig. 6D and Sup. Fig. 9B). Most interestingly, gene set enrichment analysis of immunological expression signatures showed that Treg up-regulated genes (vs. conventional T cells (Tcon)) are down-regulated in DHPS-deficient vs sufficient nTreg and vice-versa (Fig. 6E, F). Thus, peripheral DHPS-ablated (YFP+) nTreg of mosaic FoxP3 YFP-Cre *Dhps ^f/f^* Tg+/X mice appear undifferentiated.

To investigate the impact of DHPS deficiency on nTreg lineage commitment, we analyzed gene expression profiles of the thymic DHPS-deficient Treg from healthy female FoxP3 YFP-Cre *Dhps ^f/f^* Tg^+/X^ mosaic mice (Sup. Fig. 9H and 11A). Although the expression of the *FoxP3* gene was higher in DHPS-deficient (Tg^+^ YFP^+^) than DHPS-sufficient (Tg- YFP-) nTreg of the same mosaic mouse, the FoxP3 protein level was slightly lower (Sup. Fig. 11E). This was accompanied by significant downregulation of *Rorc* (Ror^γT^) gene expression in thymic DHPS-deficient vs. DHPS-sufficient Treg, further underlining strong initial linage commitment toward Treg differentiation at the thymic stage (Sup. Fig. 10C, 11F). Nevertheless, as in the case of the peripheral nTreg, the thymic DHPS-deficient nTreg displayed a lower activation status according to the levels of surface markers such as CD44, CD62L, CTLA-4, PD-1, ICOS and CD25 (Sup. Fig. 9B), which (with the exceptions of ICOS and CD62L), was not reflected at the gene expression level (Sup. Fig. 11E, F). Regulation of the major activation markers CTLA-4 and CD25 may indicate impaired protein translation since their gene levels in peripheral and thymic DHPS-deficient nTreg from mosaic mice were unchanged or up-regulated, respectively, but the surface protein levels were clearly down-regulated (Sup. Fig. 9B and Sup. Fig. 11F, F)). Moreover, although c-Myc transcript levels were higher at the thymic stage in DHPS-deficient vs. sufficient thymic Treg, the gene expression profiles of thymic DHPS-ablated Treg again very closely resembled these of c-Myc-ablated Treg as observed for the peripheral DHPS Treg (Sup. Fig. 11B and E). Moreover, crucial regulators of Treg function and survival such as *CCR9*, *Cbfa2t3*, *Slc6a19* and *Slc7a11* (Sup. Fig. 11A) were found among the most down-regulated DEGs of DHPS-deficient Treg of mosaic mice ^35,36^. These observations further indicated the crucial role of DHPS for Treg development in the thymus.

Of note, the general trend of overall gene regulation between DHPS-sufficient and DHPS-deficient DHPS Tregs from mosaic mice changed with the tissue origin of the Tregs. While most of the DEGs of thymic DHPS-deficient Treg were downregulated when compared to WT counterparts, there was an opposite trend in the Treg isolated from peripheral immune organs (Sup. Fig. 10A and 11A). This observation was reflected in the expression of several crucial regulators of Treg differentiation. For example, expression of the essential thymic Treg differentiation factor *Satb1*, which peaks at the thymic CD4^+^ CD8^+^ DP and immature CD4^+^ single-positive stages, was downregulated in thymic DHPS-deficient Treg, but upregulated in peripheral DHPS-deficient Treg when compared to their DHPS-sufficient counterparts (Fig. 6G, and Sup. Fig. 11F). The same pattern of expression was evident for the regulators of T cell differentiation *Havcr2* (TIM-3 protein) and *Themis* (Fig.6 G, Sup. Fig. D and Sup. Fig 11F). In contrast, a number of early Treg lineage commitment genes known to be upregulated at the thymic Treg precursor (tTregPrec) stage presented with opposing patterns (*Gata3, lrig1, Ikzf2, Ctal4*, *Ikzf2* (Helios), *Ikzf4* (Eos), *Tnfrsf18* (GITR) and *Tnfrsf4* (OX40)). These genes were more highly expressed in DHPS-deficient vs. DHPS-sufficient Treg in the thymus but lower in the mature peripheral Tregs (Sup. Figs. 9D, 10C and 11C,D). The third group of genes encompasses crucial regulators of Treg development and function whose expression was either unchanged or lower when compared to DHPS-sufficient counterparts in the thymus and the downregulation was more prevalent in the peripheral DHPS-deficient Treg (*Icos*, *Tigit*, *Pdcd1* (PD-1), *Ccr8, Cxcr3*, *Tnfrsf1b* (TNF-R1B), Fig. 6D, Sup. Fig. 9D and Sup. Fig. 11C,D). In addition, GSEA of genes expressed by thymic DHPS-deficient Treg indicated that the gene expression profile of these cells resembles that of peripheral Tcon rather than of thymic Treg, but at the same time remains more similar to peripheral Treg than thymic Tcon (Sup. Fig. 11E). All these observations suggest that the lack of DHPS does not impact initial linage commitment of nTreg at the thymic stage but it is critical for the terminal differentiation and functionality of nTreg (Fig. 6G).

We propose that cell cycle arrest of activated T cells upon Arg deprivation is a consequence of decreased hypusination of eIF5A. A loss of hypusination results in a decreased level of c-Myc protein, and in turn, decreased proliferation of CD4^+^ and CD8^+^ αβ T cells and generation of dysfunctional, non-terminally differentiated nTreg cells. Consequently, Treg-specific hypusination deficiency (FoxP3 YFP-Cre *Dhps ^f/f^*) leads to a systemic, acute autoimmune disease, and a pan-T cell-specific model (CD4-Cre *Dhps ^f/f^*) results in chronic inflammation and IBD-like disease wherein Treg dysfunction is accompanied by expansion of hyper-activated, pro-inflammatory WT αβ T cell escapees in the periphery and DN and CD8^+^ γδ T cells in the gut (Fig. 6H).

## Discussion

Uptake of extracellular Arg boosts T cell anti-tumor activity, central memory formation and survival ^37^. As such, Arg metabolism represents a common node for immune regulation. Numerous studies report that depletion of Arg by tumor-infiltrating myeloid cells blocks T cell proliferation and activation, exerting an immunosuppressive effect in carcinogenesis or sepsis ^1,38,39^. Although early studies suggested a role for GCN2 kinase in mediating an Arg-depletion-induced block of T cell proliferation, it was subsequently demonstrated that the GCN2 loss does not significantly influence the cytostatic effect of Arg starvation ^3,4^. Arg is also known to facilitate mTORC1 activation, a known regulator of T cell activation ^5^. However, a specific role of mTORC1 in the regulation of an Arg starvation-induced proliferation block seems largely cell-type dependent, since mTORC1 activity may also be sustained by Arg released from intracellular stores. To this end, it has been reported that Arg depletion blocks mTOR activity and induces autophagy in T cells or the Jurkat T cell line ^40^. Interestingly, using Rictor-defficient T cells Peter Murray and colleagues showed that mTORC2 (rather than mTORC1) is partially involved in the cytostatic effect of Arg starvation ^41^.

Extracellular arginine contributes to polyamine synthesis in T cells ^14,37,42^ (Fig. 1A). In turn, depletion of the extracellular Arg pool (as in some cancers and infections) leads to a decrease in the intracellular concentration of polyamines (Fig. 1B). Due to their physicochemical properties the biogenic polyamines, putrescine, spermidine and spermine, bind lipids, proteins or nucleic acids stabilize macromolecular structures, thus becoming indispensable for cellular viability and proliferation. Therefore, emptying of the intracellular polyamine pool via overexpression of spermidine acetyltransferase SAT1 leads to a stop in translation, and consequently, in cell cycle progression ^43^. In T cells, the concentration of polyamines rises after activation due to c-Myc-controlled polyamine synthesis as well as salvage pathways facilitating T cell proliferation and survival ^23,42^. Moreover, polyamines (spermidine), as known regulators of autophagy, boost functionality of memory T cells in aged individuals via eIF5A-induced transcription of TFEB ^44^. In proliferating T cells, however, Arg-depletion leads to a lowering of polyamine concentration, making an associated increase in autophagy driven by spermidine-mediated eIF5A/TFEB induction unlikely. In addition, DHPS or DOHH deficiency in CD8 T cells has recently been reported to exert no influence on autophagic flux ^45^. While an overt increase in intracellular polyamine concentrations is toxic, eIF5A activation by spermidine uptake may work in T cells from elderly individuals due to age-related decreases in polyamine levels, and consequently, eIF5A hypusination and TFEB translation. Thus, extracellular putrescine sustains proliferation under Arg-limited conditions after DFMO-mediated depletion of intracellular polyamines (Fig. 1D, Sup. Fig.1 E,F). This observation, together with the results shown in Fig. 1E-J and Sup. Fig. 1H, demonstrate an importance of the Arg-hypusine axis for T cell function. Recently, a key role for this metabolic axis in HSC differentiation towards the erythroid lineage has also been reported^46^.

Polyamines were found to control mitochondrial physiology, *e.g*. in CD8+ T cells, activity of mitochondrial trifunctional protein (MTP) is modulated by binding of spermidine and spermine ^47^. In particular, hypusination of eIF5A was shown to be necessary for translation of a subset of mitochondrial proteins involved in respiration, thus regulating cellular oxygen sensing under hypoxia ^48^, affecting alternative activation of macrophages ^13^, mediating mitochondrial dysfunction during *Drosophila* aging ^49^ or protecting a transplanted kidney against anoxia-induced cell death ^15^. Interestingly, DHPS-deficient T cells did not show defects in mitochondrial respiration after CD3/CD28-mediated activation/proliferation (Fig. 1F). Nevertheless, treatment of proliferating T cells with DHPS inhibitor GC7 indeed abruptly reduced OCR and boosted ECAR (data not shown). Therefore, the effect of a hypusination deficiency on oxidative phosphorylation seems to be context dependent.

In a recent report ^45^ Tan *et al.* using a CRIPR-Cas9 gRNA transfection-mediated KO model in murine CD8+ T cells proliferating for 2 days demonstrated that depletion of eIF5A (but to a lesser extent DHPS) downregulates translation of proteins involved in control of T cell effector functions and cell cycle progression (CDK1, T-bet, EOMES, IRF4) and mTORC1 activation (leucine transporters SLC3A2/SLC7A5). Furthermore, eIF5A deficiency resulted in decreased INFγ production in re-stimulated CD8 T cells. These data corroborate our observation from Rosa-Cre-ER-mediated genetic model of DHPS deficiency that hypusination is critical for activation-induced proliferation of T cells (Fig. 2G).

ODC-deficient T cells, with abrogated polyamine synthesis, showed skewed *in vitro* differentiation towards iTreg and decreased differentiation towards T_H_1 and T_H_17 subsets ^42^. Pearce and colleagues also reported that T_H_1 and T_H_2 cells had elevated ODC levels, enhanced polyamine synthesis and flux from extracellular sources (glutamine, arginine and methionine) when compared with iTreg, and particularly, T_H_17 cells. A recent paper describing “Compass”, an algorithm to characterize cellular metabolic status on the basis of single-cell RNA sequencing and flux analysis, showed that blocking polyamine synthesis re-directed differentiation from T_H_17 to Treg ^50^. Our data also showed that intact hypusination is not necessary for the generation of functional iTreg (pTreg) when controlled by FoxP3 expression (Sup. Fig. 8A,D). Importantly, it has been reported that hypusination deficiency when controlled by CD4 -Cre skews differentiation of naïve CD4 T cells towards proinflammatory T_H_1/T_H_17 cells but not Treg ^14^. In the previous study ^14^ deletion of ODC, DOHH or DHPS, resulted in epigenomic changes, driven by enhanced histone acetylation and leading to a loss of lineage fidelity. The underlying inflammation present in the CD4-Cre-driven mouse model of hypusination deficiency made Treg isolation based on the general activation marker CD25 challenging. Thus, the present study aimed to explore a possible nTreg involvement in the IBD pathology in an unbiased way.

We and others have demonstrated that extracellular Arg or spermidine ^33^, promotes differentiation of naïve CD4 T cells towards iTreg *in vitro* and *in vivo*. This observation could be partially explained by an impact of Arg or spermidine on autophagy or mTORC1 activation, since both are known to exert a positive effect on Treg survival and function ^51,52^. On the one hand, spermidine’s polarizing effect requires an intact autophagic machinery as shown by a lack of spermidine’s influence on the differentiation of Atg5-deficient CD4 T cells. On the other hand, arginase 2 (Arg2) enhanced the suppressive capacity of Treg *in vitro* and was advantageous for Treg accumulation in inflamed tissues ^53^. Thus, supplementation of the polyamine pool by combined Putrescine/DFMO treatment alleviated the Arg depletion-induced block in iTreg generation (Sup. Fig.6A). Consequently, microbiota-derived Arg and spermidine control colitis via potentiating Treg differentiation ^33,54^. In addition, several recent studies underline a crucial role of polyamines in maintenance of fitness and suppressive function of Treg ^55–57^

Ghosh and colleagues observed that CD4-Cre-mediated deletion of phosphoinositide-dependent protein kinase 1 (Pdk1) in αβ T cells resulted in a marked peripheral expansion of intestinal CD8 γδ T cells, colitis and rectal prolapse development ^58^. Simultaneous deletion of γδ T cells and *Pdk1* completely abolished the incidence of colitis and rectal prolapse. The authors also found that the expansion of pro-inflammatory IL-17 producing CD8 γδ T cells was caused by a dysfunction of intestinal Treg, since transfer of WT Treg prevented colitis and stopped associated weight loss. Similar disease phenotype was described upon T cell-specific overexpression of Bcl-3 ^59^. Colitis development was associated with expansion of CD8 γδ T cells and both were reversed by a transfer of WT Treg. Notably, these models to a large extent parallel the hereby reported pathology of CD4-Cre-mediated DHPS KO, although in hour hands deletion of γδ T cells only delayed the onset of a disease (Figs. 3 and 4).

Apart of its canonical role in facilitating the translation of proteins endowed with poly-proline-rich stretches, hypusinated eIF5A was recently described to play a role in ribosome-associated protein quality control ^60^ and translation of protein N-termini ^48^. Interestingly, hypusination of eIF5A was also found to regulate a fidelity of a start codon choice. Among proteins undergoing translational regulation by an eIF5A-dependent alternative start codon use is c-Myc, a master regulator of T cell activation, proliferation and function ^10^. Ribosomal stalling induced by inhibition of hypusination results in diminished translation of canonical, shorter, pro-proliferative c-Myc isoform 2 and increased translation of alternative, longer, c-Myc isoform 1 associated with growth retardation and cell death induction ^24,25^. Interestingly, the identified ribosomal pausing motive (PPA) located upstream of c-Myc coding sequence (CDS) between the alternative and canonical start codons is not conserved in mice. Nevertheless, the subsequent study by Coni S *et al*. ^26^ found that c-Myc CDS contains up to 5 PP motives mediating ribosomal pausing upon hypusination inhibition and consequently diminishing c-Myc translation (both Myc-1 and Myc-2 isoforms) in mouse and human. c-Myc is known to regulate expression of proteins mediating polyamine metabolism, including a key pathway regulator, ODC ^23^. Polyamines were also found to facilitate c-Myc translation in rat cells via Hur/Chk2 pathway ^61^. Furthermore, polyamine-hypusine axis controls malignant conversion in murine model of Myc-driven lymphoma ^27^.

Here we show that in activated T cells depletion of extracellular Arg leads to a decrease in c-Myc levels (Fig. 1H; Sup. Fig 1H) and hypusination of eIF5A (Fig. 1C, E). Both could be reversed by simultaneous treatment with putrescine and DFMO (Figs 1C, H, D, Sup. Fig. 1H) concomitant with alleviation of Arg-induced proliferation block (Fig. 1D, Sup. Fig. 1E). In line with this observation, DHPS deficiency or inhibition leads to a decrease in T cell proliferation and c-Myc levels (Fig. 1G, H, I, Sup. Fig. 1H, I). In addition, ectopic expression of c-Myc (isoform 2) prevents low Arg-induced decrease in proliferation rate (Fig. 1J). Strikingly, hypusinated eIF5A not only prevents cell cycle retardation but is sufficient to revert Arg depletion-induced decrease of c-Myc level (Fig. 1K, L and Sup. Fig. 1L). These data describe regulatory function of Arg-polyamine-hypysine-c-Myc axis. Furthermore, c-Myc was found to be absolutely required for activation and suppressive function of effector Treg ^21^. Thus, hypusination deficiency resulted not only in an almost complete abolishment of nTreg functionality and ability to activate but also in their perturbed development. As showed by GSEA, gene expression profile of thymic and peripheral DHPS-deficient nTreg closely parallels the one of c-Myc-deficient Treg. Moreover, the phenotype of peripheral DHPS-ablated nTreg is almost identical with this of c-Myc-ablated Treg. Thus, although DHPS function seems to be non-essential for initial nTreg lineage commitment in the thymus it is crucial for functionality and terminal differentiation of nTreg while/after leaving the thymus for the periphery.

## Materials and methods

### Murine strains and mouse breeding

The original mouse strain *Dhps^tm2a(EUCOMM)Wtsi^* (ESC clone ID: EPD0628_1_F05, knockout first, reporter-tagged insertion with conditional potential) was purchased from Wellcome Trust Sanger Institute (Cambridge, UK). Next, conditional allele was established according to EUCOMM/KOMP-CSD allele conversion protocol (Ed Ryder, Mouse Genetic Project, Wellcome Trust Sanger Institute) by crossing the mice with Flippase 1 transgenic (Flp1 Tg^+^) deletor strain (JAX:009086; B6.129S4-*Gt(ROSA)26Sor^tm1(FLP1)Dym^*/RainJ. After crossing the Flp1 Tg^+^ out, the resulted conditional KO DHPS mouse strain carrying *DHPS* gene (exons 2-7) flanked with loxP sites was crossed with following Cre recombinase bearing strains to obtain strains applied in the study: CD4 Cre with loxP-STOP-loxP Cre EYFP reporter (JAX:017336; STOCK Tg(Cd4-cre)1Cwi/BfluJ) x (JAX: 006148; B6.129X1-Gt(ROSA)26Sor^tm1(EYFP)Cos^/J), Rosa-Cre^ERT^^2^ (JAX:008463; B6.129-Gt(ROSA)26Sor^tm1(cre/ERT2)Tyj^/J) or FoxP3 YFP-Cre (JAX:016959, Foxp3^YFP-cre^ B6.129(Cg)-Foxp3^tm4(YFP/icre)Ayr^/J). The mice used for BM transfer were: Rag 1 KO mice (JAX:034159; B6.129S7-Rag1^tm1Mom^/J) and CD45.1 C57BL/6 congenic strain (JAX:002014, B6.SJL-Ptprca Pepcb/BoyJ). T cells used to monitor polyamine influence on c-Myc levels were isolated from mice carrying in-frame targeted mutation expressing fully functional N-terminal EGFP-c-Myc ^28^ (JAX: 021935, B6;129-Myc^tm1Slek^/J). Experiments were performed using age and gender matched littermates. Animals of both sexes were used without reference. Genotypes were confirmed by tail snip PCR as described previously. All procedures and animal maintenance were approved by the St. Jude Institutional Animal Care and Use Committee in accordance with the Guide for the Care and Use of Animals. The discrepancy between rectal prolapse development rates presented in figures Fig. 3G and Sup. Fig. 2A was caused by different breeding conditions applied for the two sets of experiments. Briefly, the onset of rectal prolapse reported in Sup. Fig 2A was observed under standard breeding conditions of St. Jude Children’s Research Hospital Animal Facility (e.g. weekly change of cage bedding, corn cob bedding applied), however the experiment shown in Fig. 3G was performed during the COVID-19 pandemic-caused restrictions, when extraordinary housing protocols were introduced in the breeding facility (bi-weekly bedding change, paper bedding), which greatly influenced microbiome of the breeding environment.

### Western blotting

Cell lysates were prepared in RIPA buffer supplemented with cOmplete protease inhibitors cocktail (Roche) and PhosStop phosphatase inhibitor cocktail (Roche) and denaturing sample buffer containing DTT or β-mercaptoethanol (Bio-Rad). Protein concentration was measured by BCA method (Pierce). SDS-PAGE was performed using pre-cast gradient gels (Criterion XT 4-12% Bis-Tris) and XT MES or XT MOPS running buffers (Bio-Rad). Western-blotting was performed by o/n wet-transfer (Bio-Rad). Nitrocellulose membranes were blocked with 10% BSA in TBS-T and all stainings were performed with antibodies suspended in 1%BSA/TBS-T. Chemiluminescence images were captured using Odyssey Fc imager (Li-Cor Biosciences) or classical Roentgen film developer system (Kodak). Antibodies used: anti-DHPS/DHS (ab190266 rabbit polyclonal, Abcam), anti-Hypusine (ABS1064 rabbit polyclonal, Millipore), anti-eIF5A1 (clone EP526Y, NB600-1077, rabbit monoclonal, Novus) anti-c-Myc (clone D84C12, #5605, rabbit monoclonal, Cell Signaling), anti-Lamin B1 (ab16048, rabbit polyclonal, Abcam), anti-Actin (clone C4, mouse monoclonal, sc47778, Santa Cruz), anti-p70 S6 Kinase (clone 49D7, #2708S, rabbit monoclonal, Cell Signaling), anti-Phospho-p70 S6 Kinase (Thr 389) (#9205, rabbit polyclonal, Cell Signaling). Relative quantitation of WB band intensity as performed by ImageJ software v. 1.53k (NIH) according to the protocol “Quantifications of Western Blots with ImageJ” by Hossein Davarinejad https://www.yorku.ca/yisheng/Internal/Protocols/ImageJ.pdf

### Real time quantitative reverse transcription PCR (qRT-PCR)

RNA was isolated using ‘‘RNeasy’’ kit (Qiagen) with on-column DNAse treatment according to the manufacturer’s instructions. Total RNA was reverse-transcribed using the M-MLV reverse transcriptase, “RNAse OUT” recombinant ribonuclease inhibitor (Invitrogen, Thermo) and oligo dT (16) primers. Quantitative real-time-PCR was performed using the ‘‘SYBR Green PCR Master Mix’’ (Applied Biosystems, Thermo). Gene expression was analyzed using the 7500 Real-Time PCR Systems and Sequence Detection Software, Applied Biosystems, v. 1.4. Samples were run in triplicate. The relative abundance of c-Myc mRNA was determined by normalization to that of β-2-microglobulin mRNA and calculated according to the 2-ΔΔCt method. The sequences of primers used were reported before ^23^.

### Bone marrow transfer

Recipient Rag1 −/− mice were irradiated with 900 rad and bone marrow cells isolated from donor mice were transferred within 4 hours after irradiation. Donor mice were euthanized, bone-marrow cells were harvested from femur and tibia, and red blood cells were removed by hypotonic lysis. Cells were resuspended at 10×10^6^ cells/200 mL in sterile PBS and injected into the tail vein of irradiated recipient mice. Subsequently mice were treated with Baytril (enrofloxacin) solution in drinking water for 3 weeks.

### Seahorse respirometry

Mitochondrial function and glycolytic flux were determined using Seahorse XFe 96 extracellular flux analyzer (Seahorse, Agilent) as oxygen consumption rate (OCR) and extracellular acidification (ECAR) rate using “Mito-stress test” injection strategy. T cells (resting or activated) were plated onto 96-well plate and attached using Cell Tak cell adhesive (Corning) at concentration of 2x 10^5^ cells/well. FBS-free Seahorse XF RPMI medium (without Phenol Red, Agilent) was supplemented with 2 mM glutamine, 1 mM sodium pyruvate and 2 g/L glucose. Measurements were performed at basal state and following serial injections of: oligomycin (1 μM), FCCP (0.5 μM) and rotenone/antimycin A (0.5 μM/1 μM). All reagents were purchased from Sigma and prepared as stocks in absolute EtOH. Data were recorded and analyzed using Wave 2.4.3. (Agilent Seahorse Biosciences) software.

### Immunofluorescence and confocal microscopy

Tissues were fixed in 4% paraformaldehyde prior to embedding in tissue freezing medium. 10µm thick cryosections were blocked in PBS containing 2% bovine serum albumin, 5% normal donkey serum and 0.05% Tween-20 followed by incubation with antibodies as indicated (CD45; clone 30-F11, CD3; clone 17A2, CD8; clone 53-5.8, B220; clone RA3-6B2, CD11b; clone M1/70, F4/80; clone BM8, TCRγδ; clone GL3, FoxP3; clone FJK-16s, CD71; Sections were washed in PBS followed by incubation with fluorescent secondary antibodies as appropriate (Thermofisher) and Dylight488-conjugated tomato lectin where indicated (VectorLabs; catalog DL-1174-1). Sections were mounted with Vectashield Vibrance mounting media with DAPI (Vector Laboratories; Catalog H-1800) and imaged using an inverted Ti2 eclipse microscope (Nikon Instruments) equipped with a 20X 0.75 NA Plan Apo objective, SOLA light engine LED light source (Lumencorp) and Orca Fusion digital CMOS camera (Hamamatsu). Images were acquired and analyzed using NIS Elements software, version 5.30.05 (Nikon Instruments). Purified macrophages were cultured on chambered coverslips (Ibidi) prior to fixation with 4% PFA for 10min. Cells were permeabilized with 0.1% Triton-100 for 3 min prior to blocking as described above. Cells were incubated with antibodies directed against Ter119 and CD71 as above, with fluorescently conjugated phalloidin (Thermofisher) utilized to detect F-actin. Cells were imaged using a Marianas spinning disk confocal (3i; Intelligent Imaging Innovations) equipped with Sora (Yokagawa), Prime 95B sCMOS camera (Photometrics) and a 1.45 NA 100X oil objective. Images were acquired and analyzed using Slidebook software version 6.0.24 (3i).

### Histopathological analysis

Tissues were fixed with 10% neutral buffered formalin and embedded in paraffin. Deparaffinized sections were stained with hematoxylin and eosin (Richard-Allan Scientific). Images were acquired on a ScanScope XT scanner and digitized to scalable images up to a 20× objective (Leica Biosystems).

### Complete blood counts and serum cytokines measurement

Blood samples (+1% EDTA) were analyzed for complete blood counts on a Forecyte multispecies hematology system (Oxford Science). The reticulocytes were also manually counted on blood smears after staining. Serum was separated using Microtainer Serum Separator tubes (BD) and cytokines were measured using a customized kit MCYTOMAG-70K-25C Mouse Cytokine/ Chemokine Magnetic Bead Panel for GM-CSF, IFN-γ, IL-10, IL-12p40, IL-12p70, IL-13, IL-15, IL-17A/CTLA8, IL-1α, IL-1β, IL-2, IL-4, IL-5, IL-6, IL-7, IL-9, IP-10/CXCL10, KC/GROa/CXCL1, MCP-1/CCL2, MIP-1α/CCL3, MIP-1β/CCL4, MIP-2/CXCL2, RANTES/CCL5, TNF-α, G-CSF (EMD Millipore). Results were collected and analyzed with a Bio-Plex 200 System (Bio-Rad) and xPONENT software.

### Cell culture, cell lines and primary cell isolation

All cells used in this study were cultured at 37 °C with 5% CO_2_. Jurkat E6-1 T cells (TIB-152, ATCC) or primary murine T cells FACS-sorted or MACS-isolated (pan T Cell Isolation Kit II, mouse, Miltenyi) were cultured in RPMI medium + 10% FBS supplemented with penicillin/streptomycin (100 U/ml) and glutamine (4 mM) (Jurkat cells) or additionally with sodium pyruvate (1 mM), non-essential amino acid solution (1:100) and 50 μM 2-Mercaptoethanol. All reagents were from Gibco. The Arg deficient/sufficient medium applied for monitoring of the effects of Arg deficiency (with exception of the use of L-arginase from bovine liver - 10 U/ml, #A3233 Sigma) or uptake and turnover of ^13^C-U-Arg (Thermo) was prepared using SILAC RPMI medium (#R1780 Sigma), 10 % dialyzed FBS (dFBS, 3x 8 h dialyzed using PBS and 2 kDa dialysis pouches, Pierce) supplemented with L-Leu (0.38 mM), L-Lys hydrochloride (0.22 mM) +/− L-Arg (1.15 mM) according to standard RPMI composition. If the T cells were CD3/CD28-activated 48 h before the medium change media were additionally supplemented with recombinant murine IL-2 (5 ng/ml; Peprotech). T cells isolated from Rosa-Cre^ERT^^2^ *Dhps*^f/f^ mice were treated *in vitro* with 4-OH-tamoxifen (6 days, 500 nM in DMSO) for 6 days (+ 5ng/ml IL-7) and the KO was confirmed by PCR.

### Proliferation, cell cycle and cell death analysis

For monitoring proliferation rate Jurkat T cells or primary murine T cells were stained with Cell Trace Violet (CTV) or CFSE (Thermo) according to the manufacturer’s instruction. If not stated differently primary T cells were stained eighter prior to activation (*e.g*., plate-bound agonistic anti-CD3/CD28 antibodies - 4μg/ml PBS each antibody; dendritic cells + soluble anti-CD3 antibody; 1.5μg/ml) or after 48h of CD3/CD28-induced activation (*e.g.* +/− Arg or GC7 experiments). Proliferation rate was also monitored using EdU pulse and Click-iT® EdU Flow Cytometry Assay Kit Alexa Fluor 647 (Molecular probes/Thermo cat. no. C10419) according to manufacturer’s protocol. In the case of cell cycle monitoring EdU staining was combined with propidium iodide (PI) DNA staining according to the modified EdU protocol reported by Krishan A. *et. al* ^62^. Cell death was analyzed by propidium iodide (PI) exclusion (2 μg/ml) method and FACS (SSC/PI fluorescence plot). Inhibition of proliferation (as in Sup. Fig. 1E) was quantified as the increase in mean fluorescence intensity (MFI), calculated according to the following formula: Inhibition of proliferation (%) = (([MFI _plus Arg_ -MFI _no Arg (or no Arg + Putr/DFMO)_) / MFI _no Arg (or no Arg + Putr/DFMO)_) x 100, according to the method described in ^63^.

### Transient transfection and plasmids

Plasmids cMYC-GFP (pcDNA 3.1; Plasmid #42142, AddGene) and pcDNA3-GFP (Plasmid #129020; AddGene) were purified from bacterial cultures with QIAGEN Maxi Plasmid kit (QIAGEN). Jurkat T cells were transiently transfected with 1.5 μg of plasmid DNA 1×10^6^ cells using Amaxa® Cell Line Nucleofector® Kit V (Lonza) and Jurkat-optimized protocol X-001 (Nucleofector® II Device) according to the manufacturer’s protocol.

### GC-MS-mediated polyamine measurements and ^13^C tracing

For Jurkat E6-1 T cells polyamine content and isotopomeric distribution were measured essentially according to the method published by Chen GG *et al.* ^64^. Jurkat T cells were pulsed with 1.15mM of labelled (^13^C-U-Arg) or non-labelled Arg in RPMI medium + dFBS for 4 or 8 h. 1.15 6-7 x 10^7^ cells were used for each sample/condition (equal numbers), washed with ice-cold PBS, submitted for sonication and extraction/2-step derivatization procedure according to the protocol by Chen GG *et al.* ^64^. Chromatographic and detection conditions were essentially according to the procedure by Chen GG *et al.* ^64^. Briefly, extraction was performed using 10% NaCl, pH=1 HPLC-grade water with added 0.5 μg/ml 1,7-diaminoheptane (DAH) as internal standard. After sonication on ice and clearing by centrifugation the water extracts were 2 times extracted with 2 x vol. of diethyl ether for 10 min with shaking. Water fractions were collected, pH was adjusted to 10 +/− 1 and derivatized (1^st^ step) by 30 min mixing with 2:0.1 (v/v) solution of (+)-1-(9-fluoroenyl) ethyl chloroformate (ECF) at RT. Ether layer was collected, dried under nitrogen steam, dissolved in 100 μl ethyl acetate, mixed with 200 μl trifluoroacetic anhydrate, 1 h heated at 75 °C (2^nd^ step derivatization), evaporated to dryness under nitrogen stream and dissolved in ethyl acetate. Samples were analyzed in split-less mode using Agilent 7890B GC system equipped with a 5977B MSD, Agilent VF5ms, Agilent LS HP-5MS, 30 m x 0.25 mm x 0.25 μm, helium carrier gas and Mass Hunter software package. Chromatographic gradient conditions: separation time 25 min; ramp starts at 140 °C to 210 °C at 8 °C/min 1 min, hold for 2 min, ramp to 300 °C at 20°C/min; hold for 4 min; ramp to 320°C at 20°C/min and hold for 4 min. MSD settings: source 200°C; quadrupole 150°C; interface 250°C; injector 260°C; EI source 70 eV, EI pressure 1.8 x 10 ^−5^ torr. Signals were acquired under SIM mode conditions according to Chen GG *et al.* ^64^ (see Supplementary Table 3) as well as in scan mode (full scan range 10-700 m/z at 2.0 scans/s monitored for 5 to 25 min). Enrichment in ^13^C-labelled isotopomers was corrected by their natural abundance using ‘‘standard Arg’’ medium-incubated samples as reference and MassHunter software.

### Polyamine and amino acid measurements and tracing of ^13^C-labelled isotopomers

T cells activated with plate-bound agonistic anti-CD3/CD28 antibodies for 48 h were washed and transferred to Arg-deficient RPMI supplemented with 1.15 mM of ^13^C-U-Arg (Thermo) or non-labelled Arg, dFBS and IL-2 for 16 h (see “Cell culture, cell lines and primary cell isolation” section). Next, cells were washed with ice-cold saline and pellets were snap frozen in liq. N_2_. The extraction of hydrophilic compounds was performed using three-phase solvent mix as described before ^65^. After re-suspending in 0.15 mL of ice-col saline, cells were mixed with 1.2 mL of chloroform/methanol/water (3:4:1, v/v/v + 1nM warfarin as internal standard) and homogenized using a Bead Ruptor Elite (OMNI international, Kennesaw GA, USA) for 30 sec at 8 m/s. After centrifugation step, the upper aqueous phases were snap-frozen and lyophilized. Derivatization and detection were based on procedure reported by Sharma G. et al. ^66^. Upon re-suspension in 10 μl of water/acetonitrile (8:2 v/v) samples were mixed with 35 μl of 100 mM sodium borate (pH 9), and 10 μl of derivatizing reagent - the 6-aminoquinolyl-N-hydroxysuccinimidyl carbamate (AQC, 10 mM in acetonitrile, Cayman Chemical) and incubated at 55°C for 15 min. Chromatographic separation was performed using Vanquish Horizon UHPLC system (Thermo Fisher Scientific) and linear gradient: 0-0.5 min 2% B; 0.5-1.5 min 2% to 96% B; 1.5-2.5 min 96% B; 2.5-3.5 min 96 to 2% B; 3.5-5 min 2% B where a mobile phase A - water/acetonitrile (97:3, v/v) + 10 mM ammonium acetate and 10 mM ammonium hydroxide and mobile phase B - acetonitrile. The Accucore C30 (250 x 2.1 mm, 2.6 mm) (Thermo Fisher Scientific) column was operated at 45 °C with the flow rate 300 μL/min and the injection volume 15 μL. All LC/MS solvents and reagents were from Thermo Fisher Scientific of the highest purity available (water, acetonitrile, ammonium acetate, ammonium hydroxide). Samples were analyzed using exact mass Thermo Scientific Q Exactive hybrid quadrupole-Orbitrap mass spectrometer (QE-MS) (Thermo Fisher Scientific) equipped with a HESI-II probe operated in the negative ion mode using a targeted selected ion monitoring with data-dependent MS/MS method (tSIM/dd-MS^2^). The QE-MS was operated at a resolution of 140,000 (FWHM, at m/z 200), AGC targeted of 1×10^6^, max. injection time 80 msec. For the dd-MS^2^ conditions a resolution of 35,000 was used, AGC targeted of 1×10^5^, max injection time 40 msec, MS^2^ isolation width 0.5 m/z and NCE 35. The source operating conditions were: sheath gas flow 45, aux gas flow 8, sweep gas 1, spray voltage 2.6 kV in a negative ion mode, capillary temp. 325°C, s-lenses RF level 55, aux gas heater 325°C. The monitored parent/daughter ions and the retention-time windows for each amino acid are listed in Supplementary Table 4. The acquired tSIM data was processed using the software package Skyline 21.2 (MacCoss Lab Software).

### Isolation of murine intestinal intraepithelial (IELT) and lamina propria (LP) lymphocytes

IEL and LP lymphocytes were isolated using Lamina Propria Dissociation Kit mouse (cat. no. 130-097-410 Miltenyi Biotec) and gentleMACS Octo Dissociator (Miltenyi Biotec) according to the manufacturer’s protocol. Cells were further purified with a final Ficoll gradient centrifugation step and washing before downstream processing.

### In vitro generation of inducible T reg cells (iTreg)

iTreg were generated according to the protocol by Fantini M.C. et al.^67^. 2 x 10^6^ CD4+ CD25+ naïve, FACS-sorted murine T cells were activated by plate-bound agonistic ant-CD3 antibody (10 μg/ml) and soluble anti-CD28 antibody (2 μg/ml) in the presence of TGF-β1 (5 ng/ml) and expanded for 5 days.

### Treg suppression assay

Naïve CD45.1 CD4+ T cells (CD4+ CD25- population), DCs (CD4- CD11c+) were freshly isolated from WT mice. WT or KO Treg (CD4+, CD25+ high and YFP−/+ respectively) were isolated from sick FoxP3 YFP-Cre^+^ Tg+/Y *Dhps^f/f^* male or FoxP3 YFP-Cre^+^ Tg+/Tg+ *Dhp^f/f^* female mice or healthy FoxP3Cre^+^ Tg+/X *Dhps^f/f^* mosaic female mice. Naïve CD4+ T cells were stained with CTV, mixed with DCs and agonistic anti-CD3 antibody (1.5 μg/ml). Naïve CD4+ T cells were titrated with at least 40-50 x 10^3^ WT or KO Treg staring at 1:1 ratio. Proliferation of activated CTV-positive CD4+ T cells was assessed after 3 days by FACS.

### Protein production and protein transfection

Hypusinated and non-hypusinated recombinant eIF5A proteins were produced and purified by the Protein Production facility of the St. Jude Children’s Research Hospital. The proteins were generated using pST39-based bacterial expression vectors: (i) for His-tagged eIF5A and (ii) polycistronic vector encoding His-tagged eIF5A, DHPS and DOHH enzymes for hypusination, curtesy of the dr. Myung Hee Park (National Institute of Dental and Craniofacial Research, National Institutes of Health). The vectors were previously published by Park J. H. *et. al.* ^29^. Jurkat T cells were transfected with 7 μg of each protein per 1.5×10^6^ cells using XFect Protein Transfection (Clontech) according to the producer’s protocol.

### Gene expression analysis

Total cellular RNA was isolated by RNeasy Micro or Mini kits (Qiagen) with on column DNase digest. RNA quality control and cDNA library generation for microarray and RNAseq assays were performed by the Hartwell Center for Biotechnology, St. Jude Children’s Research Hospital using 2100 Bioanalyzer RNA 6000 Nano assay (Agilent) and TruSeq Stranded mRNA kits (Illumina), respectively. For microarray analysis of γδ Tcell transcriptome Mouse Clariom S array (Affymetrix) was applied. RNAseq samples were subjected to 100 cycle paired-end sequencing on the Illumina HiSeq platform (transcriptome analysis of peripheral Treg) or NovaSeq platform (transcriptome analysis of thymic Treg).

#### Microarray analysis of transcriptome of γδ T cells

Microarray CEL files were processed in R/Bioconductor using *oligo* ^68^ with robust multi-array average (RMA) background correction, quantile normalization, and probe-set summarization ^69^; arrays were assessed by standard QC (e.g., intensity distributions, RLE and PCA), low-signal/ambiguous features were filtered, and differential expression was tested using linear models with empirical Bayes moderation in *limma* ^70^ with multiple-testing correction by the Benjamini–Hochberg false discovery rate ^71^.

#### RNAseq analysis of transcriptome of DHPS KO Treg from peripheral immune organs

Gene-level quantifications from RSEM ^72^ were imported with *tximport* ^73^ and analyzed with DESeq2 ^74^ using median-of-ratios normalization and Wald tests; outlier samples identified by QC (RLE/PCA) were excluded, and paired/blocked comparisons (when applicable) were modeled by including animal ID as a covariate. Gene set enrichment analysis on ranked RNA-seq results was performed using clusterProfiler ^75^ with MSigDB gene sets ^76^.

#### RNAseq analysis of transcriptome of DHPS KO Treg from thymus

Paired-end sequencing reads were mapped by the pipeline of St. Jude Center for Applied Bioinformatics. The reads were trimmed using Trim Galore (https://github.com/FelixKrueger/TrimGalore) with default parameters. Reads were aligned to the reference mouse mm10 assembly sequences using STAR. The resulting alignments, recorded in BAM file, were sorted, indexed and marked for duplicates with Picard MarkDuplicates function. Transcript quantification was calculated using RSEM. Genes were filtered to retain those with CPM > 1 in at least the minimum group size, libraries were TMM-normalized, dispersions were estimated, and voom-transformed expression values were used for linear modeling with limma and empirical Bayes moderation to test specified contrasts, reporting log2 fold-changes and Benjamini–Hochberg FDR. For pathway analysis, preranked GSEA was run with clusterProfiler using ranked gene lists (e.g., by logFC) against MSigDB gene sets retrieved via msigdbr.

### Adaptive bone marrow transfer experiments

Bone marrow was isolated by flushing tibia and femur bones with culture medium and 16G syringe followed by the hypotonic red blood cell lysis. Next, bone marrow cells were suspended in endotoxin-free PBS and injected at 4-6 x 10^6^ cells / mouse into sex-matched and lethally irradiated (900 rad) 3-5 months old Rag 1 KO (B6.129S7-*Rag1^tm1Mom^*/J, Jackson Laboratory) recipient mice.

### Flow cytometry

For FACS immunophenotyping or cell sorting fresh, splenocytes, lymph node or intestinal preparations were surface stained with following antibodies: anti-CD3e (clone 145-2C11), TCRγ (clone GL-3), CD44 (clone IM7 BD Pharmingen), CD62L (clone MEL-14), CD19 (clone 1D3, BD Pharmingen), NK1.1 (clone PK136, BD Bioscience), CD4 (clone RM4-5), CD8a, (clone 53-6.7, BD Pharmingen), CD11c (clone HL3), CD11b (clone M1/70), Ly-6G (clone 1A8, BD Bioscience), F4/80 (clone BM8, eBioscience), KLRG1 (clone 2F1, eBioscience), CD127 (clone A7R34), Tim-3 (clone 8B.2C12, eBioscience), PD-1 (clone RMP1-30 or J43, eBioscience), CTLA4 (clone UC10-4B9), ICOS (clone C398.4A), CD45.1 (clone A20, eBioscience), CD25 (clone PC61.5), CD69 (clone H1.2F3), GITR (clone DTA-1). All antibodies were from BioLegend unless indicated otherwise.

Intracellular cytokine levels were assessed after 6 h of CD3/CD28 stimulation with simultaneous treatment with brefeldin A (3 μg/ml, eBioscience) and fixation/permeabilization according with the producers protocol (BD Cytofix/Cytoperm™ Fixation/Permeabilization Kit, BD Biosciences). Transcription factors (e.g. FoxP3), c-Myc, YFP were stained after cell fixation/permeabilization with FoxP3 Buffer Set (BioLegend). Antibodies used for intracellular FACS staining: (i) fluorochrome-conjugated antibodies: IL-2 (clone JES6-5H4), IFN-γ (clone XMG1.2), TNF-α (clone MP6-XT22), IL-17A (clone eBio17B7), FoxP3 (clone FJK-16s, Invitrogen), T-bet (clone eBio4B10, eBioscience), Gata-3 (clone TWAJ, eBioscience), RORγT (clone eBio4B10, eBioscience), EOMES (clone dan11mag, Invitrogen), Helios (clone 22F6, Invitrogen); (ii) primary antibodies: anti-GFP/YFP (rabbit, #600-401-215, Rockland); (iii) Alexa 488-labelled or Alexa647-labelled anti-rabbit secondary antibodies (Thermofisher).

FACS data were analyzed with FlowJo ver. 10.9.0 or ver. 9.9.6.

## Statistical analysis

In general, figure legends provide description of sample sizes and statistical tests performed. Data were plotted and analyzed by GraphPad Prism ver. 10.0.03 software. Differences were considered statistically significant when the p-value was less than 0.05.

## Data availability

Transcriptomic data were deposited to the Gene Expression Omnibus under accession code GSE221909

## Acknowledgments

We thank Dr. Myung Hee Park (NIDCR, NIH) for generous gift of bacterial vectors used for production of non-hypusiated and hypusinated His-eIF5A proteins and Dr. Hongbo Chi for providing us with FoxP3 YFP-Cre (JAX:016959, Foxp3^YFP-cre^ B6.129(Cg)-Foxp3^tm4(YFP/icre)Ayr^/J mice. We sincerely thank Dr. Mao Yang for help with animal breeding and crossing, Patrick Fitzgerald for skillful help with plasmid production for protein purification and Dr. RK Subbarao Malireddi for Bio-Plex measurements.

## Author Contributions

M.M.K. - conceived the project, designed, performed the experiments, interpreted results, and wrote the manuscript; K.C.V. – helped with bone-marrow transfer experiments and edited the manuscript. C.S.G. – performed the confocal stainings, imaging and data analysis. G.P. – performed LC-MS measurements and data analysis, GC-MS data acquisition and help with analysis. M.J.C – performed bioinformatic data analysis (peripheral Treg RNAseq and microarray). S.P. – performed bioinformatic data analysis (thymic Treg RNAseq). L.J.J. – performed histopathological analysis. H.K. – helped with bone marrow transfers. D.R.G. supervised the experimental designs, interpreted the results, and wrote the manuscript.

---

**Supplementary Figure 1.**
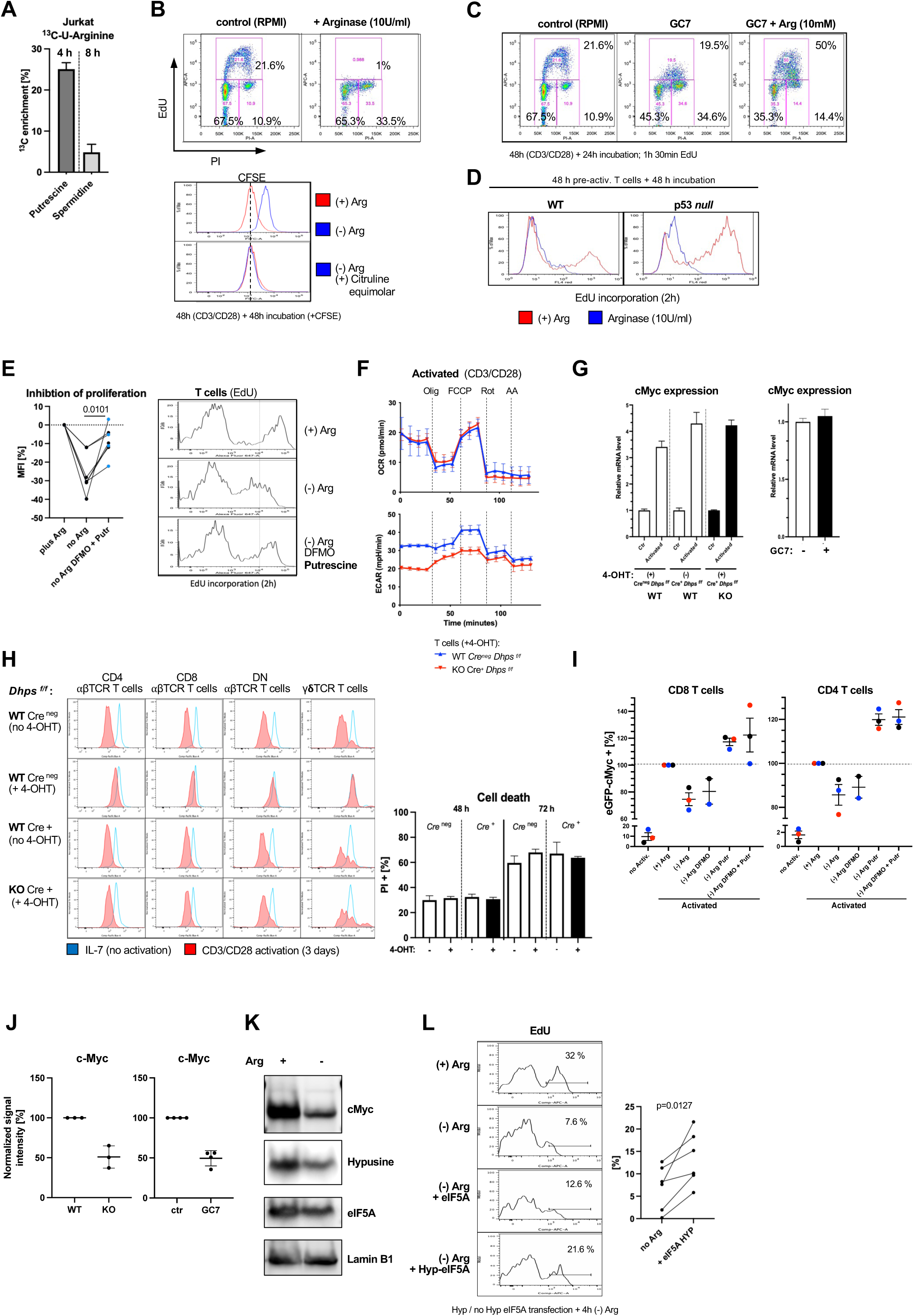
Inhibition of hypusination mediates proliferation block in T cells upon arginine deprivation. **A,** Enrichment of ^13^C-U-Putrescine and ^13^C-U-Spermidine above basal level after 4 h or 8 h of incubation of Jurkat T cells in ^13^C-U-Arg medium. **B**, Upper panel, 48 h CD3/CD28-activated T cells treated 24 h with bovine arginase (10U/ml) pulsed 1 h 30 min with EdU and PI-stained; lower panel, 48 h CD3/CD28-activated T cells were CFSE-stained and transferred to RPMI + IL-2 +/− Arg or no Arg + 1 mM citrulline for 24 h. **C**, 48 h CD3/CD28-activated T cells were treated with 25 µM GC7 (RPMI) for 24 h +/− extra Arg (10mM) + 1 h 30 min EdU pulse + Pi staining. **D**, 48 h CD3/CD28-activated WT or p53 KO T cells transferred to medium +/− bovine arginase (10U/ml) for 24 h and pulsed with EdU for 1h 30 min. **E**, 2 days CD3/CD28-activated WT T cells were stained with CTV or CFSE and transferred to new media +/− Arg +/− DFMO (3 mM) + putrescine (1 mM, black or 8 mM, blue): left panel, results of 5 independent experiments shown as “Inhibition of proliferation [%]” as described in Materials and Methods, paired, two-sided Student’s t test; right panel, EdU staining demonstrating DNA replication rate, EdU pulse 2 h). **F**, Rosa-CreERT^+^ *Dhps*^f/f^ (KO) or Rosa-CreERT^neg^ *Dhps*^f/f^ (WT) T cells were 4-OH-tamoxifen-treated (6-7 days, 500 nM, *in vitro*), CD3/CD28-activated for 2 days and OCR/ECAR was measured by Seahorse respirometryq. **G**, RT-PCR assessed levels of cMyc mRNA in: 4-OH-tamoxifen +/− (6 days, 500 nM, *in vitro*) Rosa-Cre-ER DHPS WT (Rosa-CreERT^neg^ *Dhps* ^f/f^ + 4-OHT or Rosa-CreERT^+^ *Dhps* ^f/f^ no 4-OHT) or KO (Rosa-CreERT^+^ *Dhps* ^f/f^ + 4-OHT) T cells after CD3/CD28-activation for 2 days (left panel) or in WT T cells CD3/CD28-activated for 2 days and then treated +/− GC7 (25 μM, o/n, right panel). **H**, Rosa-Cre-ER DHPS KO or WT T cells (as in **F**) tamoxifen-treated (6 days, *in vitro*) were CD3/CD28 activated for 48 or 72 h and assessed for proliferation (CTV, left panel) or cell death (PI exclusion, right panel). **I**, Results of 3 additional independent experiments to Fig.1H, distinguished by 3 color markers. Levels of EGFP-cMyc for (+) Arg media set to 100%. **J**, Results of 3 (left panel) or 4 (right panel) independent experiments as in Fig. 1I, band intensity calculated as described in Materials and Methods. **K**, Jurkat T cells were transferred for 1 day to Arg +/− medium and protein levels were checked by WB. **L**, Results of 6 independent experiments as in Fig 1K, L. Paired, two-sided two-tailed Student’s *t*-test (E, L).

**Supplementary Figure 2.**
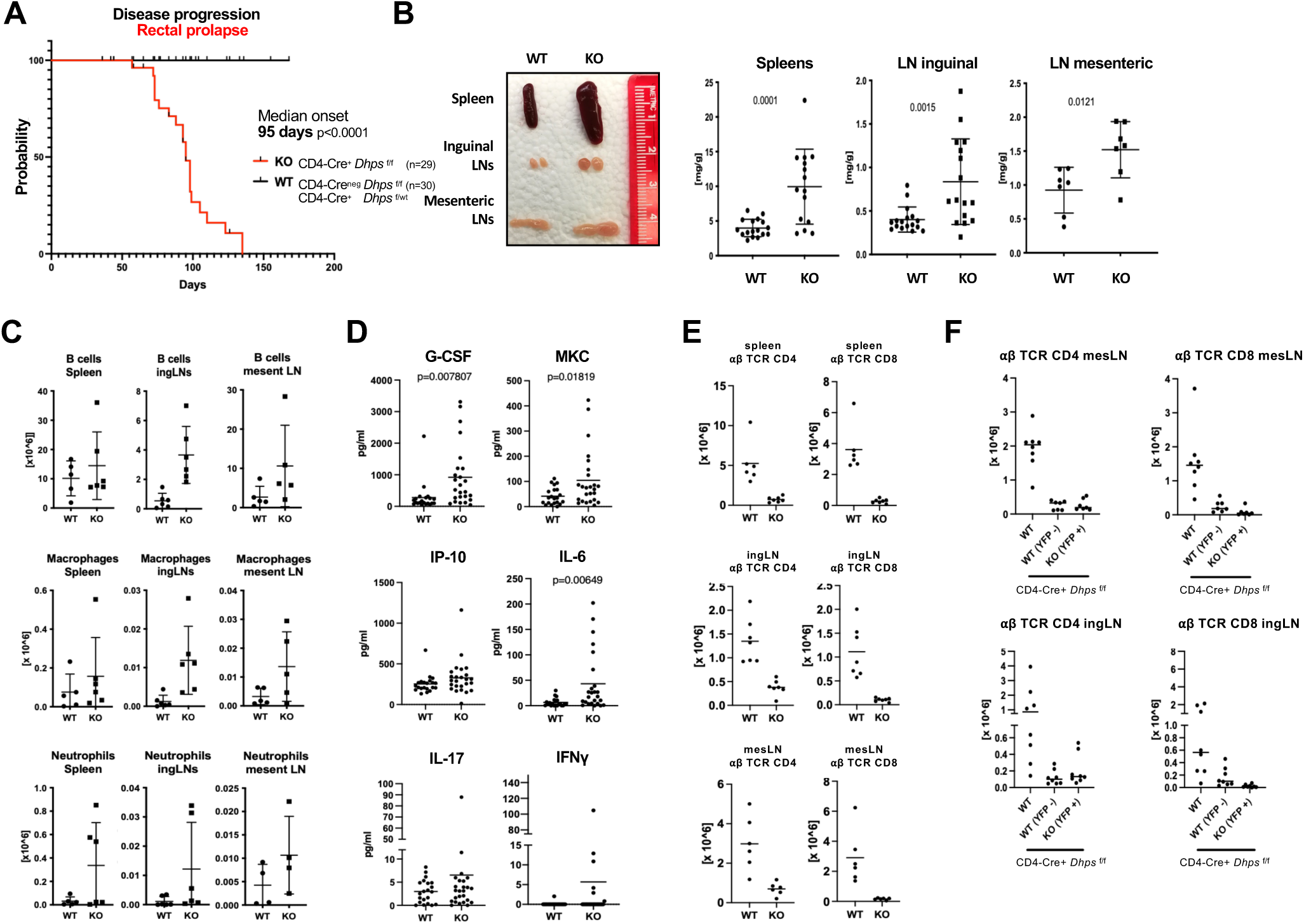
IBD in CD4-Cre DHPS KO mice, associated inflammation and expansion of activated WT αβ T cells ‘escapees’. **A-F**, IBD-afflicted CD4 Cre DHPS KO (CD4-Cre+ *Dhps* ^f/f^, n=29) mice vs WT (CD4-Cre^neg^ *Dhps* ^f/f^ or CD4-Cre^+^ *Dhps* ^f/wt^ n=30) littermate controls. **A**, IBD progression rate (development of rectal prolapse, grade 2-3) in CD4-Cre DHPS KO mice; Log-rank (Mantel-Cox) test *p*<0.0001; Gahan-Breslow-Wilcoxon test *p*<0.0001 **B**, Size and mass (normalized to body mass) of spleens, inguinal lymph nodes and mesenteric lymph nodes. **C**, Numbers of B cells, macrophages and neutrophils. **D**, Total numbers of αβ T cells in spleens, inguinal and mesenteric lymph nodes. **E**, Cytokine concentration in sera. **F**, Numbers of KO (YFP^+^) and WT (YFP^−^) escapees in mesenteric or inguinal lymph nodes in IBD-afflicted CD4 Cre DHPS KO (CD4-Cre^+^ *Dhps* ^f/f^ loxP-STOP-loxP Cre EYFP) or WT (CD4-Cre^neg^ *Dhps* ^f/f^ loxP-STOP-loxP Cre EYFP) mice. **G**, αβ T cells from IBD-afflicted mice were sorted (+/− YFP) and cMyc protein level was checked.

**Supplementary Figure 3.**
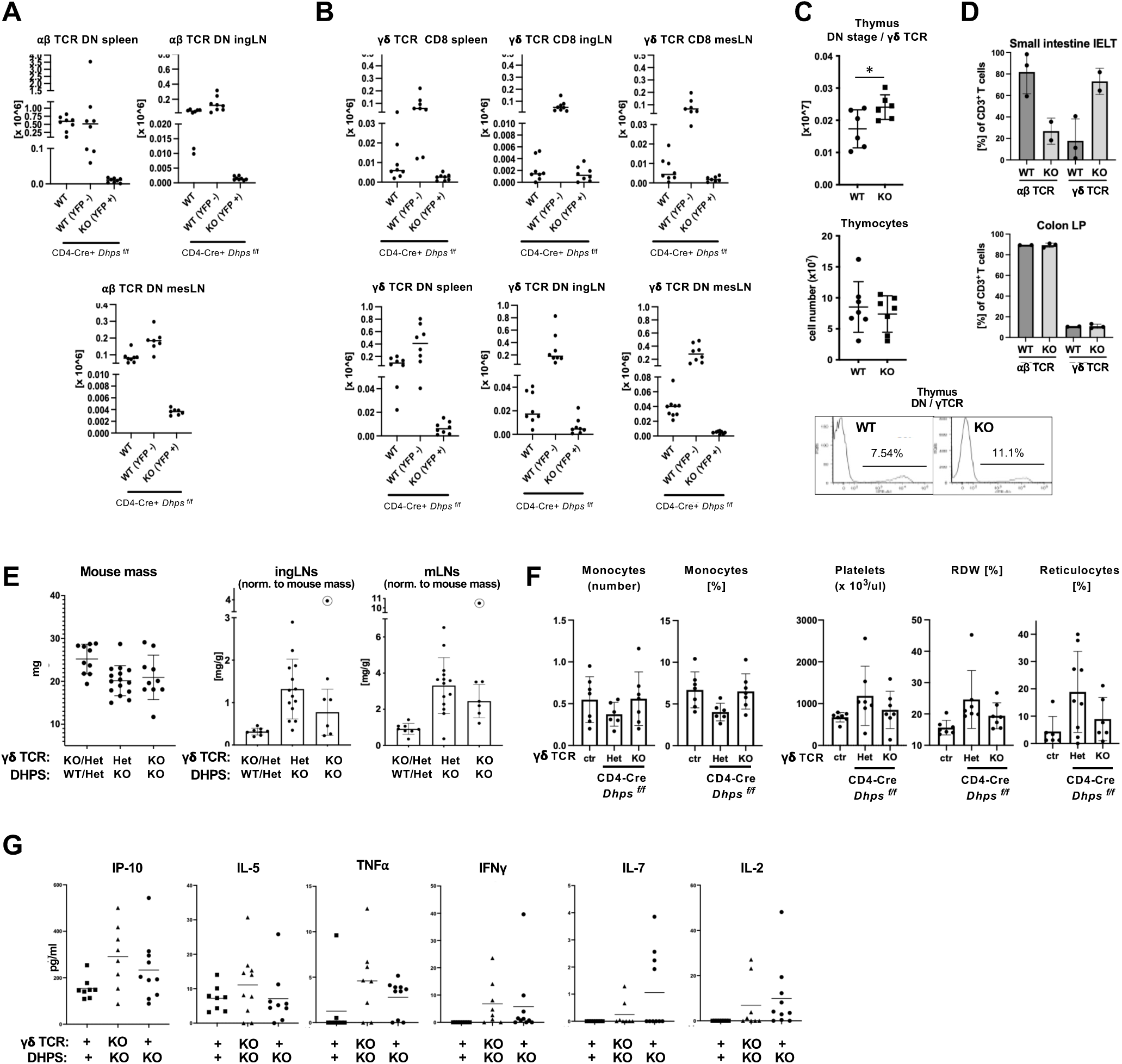
IBD in CD4-Cre DHPS KO mice is accompanied by the expansion of pro-inflammatory γδ T cells. **A-D,** IBD-afflicted CD4 Cre DHPS KO (CD4-Cre^+^ *Dhps* ^f/f^) mice vs WT (CD4-Cre^neg^ *Dhps* ^f/f^) littermate controls. **A-B**, Total numbers of DN αβ T cells (A) and DN or CD8^=^ γδ T cells (B) in spleens, inguinal and mesenteric lymph nodes. **C**, Generation of γδ T cells in thymus. Upper panel – number of γδ T cells at the DN stage vs. total number of thymocytes. Lower panel – exemplary plots of percentage of TCRγ^+^ T cells at the DN stage in thymus. **D**, Percentage of γδ T cells [% of T cells] in small intestine or colon lamina propria (LP). **E**-**G**, Mice deficient in γδ and DHPS (δTCR ^−/−^ CD4-Cre^+^ *Dhps*^f/f^), mice deficient in DHPS only (δTCR ^−/+^ CD4-Cre^+^ *Dhps*^f/f^) and δTCR^+/−^ CD4-Cre^+^ *Dhps*^wt/f^ or δTCR ^+/−^ CD4-Cre^neg^ *Dhpsf*^/f^ (*i.e.* Het/WT) littermate controls. **E**, Mouse body mass (left panel) and organ mass normalized to body mass (right panel; circled values – outliers, Grubbs’s test (α=0.05)). **F, G**, Monocytes and platelets (F) and cytokine concentrations (G) in blood of IBD-afflicted animals.

**Supplementary Figure 4.**
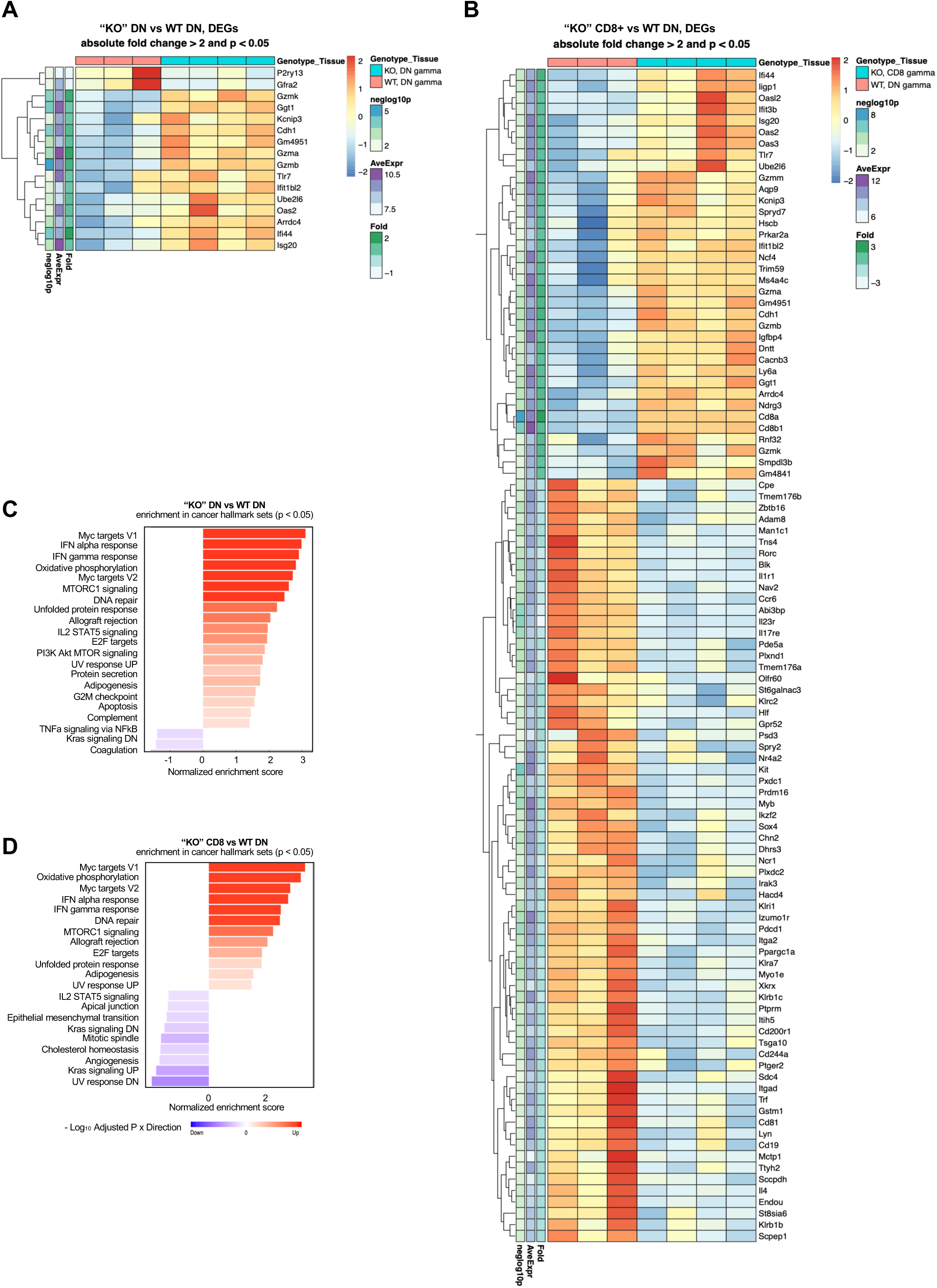
Gene expression profiles of γδ T cells in CD4-Cre DHPS KO mice and WT control littermates. **A, B,** Heat maps of differentially expressed genes (DEGs) between DN γδ T cells from KO (CD4-Cre^+^ *Dhps* ^f/f^) mice and DN γδ T cells from WT (CD4-Cre^neg^ *Dhps* ^f/f^) mice (A) and between CD8 γδ T cells from KO mice and DN γδ T cells from WT mice (B). **C**, **D**, GSEA of cancer hallmark gene sets: DN γδ T cells of KO mice vs DN γδ T cells of WT mice (C), CD8 γδ T cells of KO mice vs DN γδ T cells of WT mice.

**Supplementary Figure 5.**
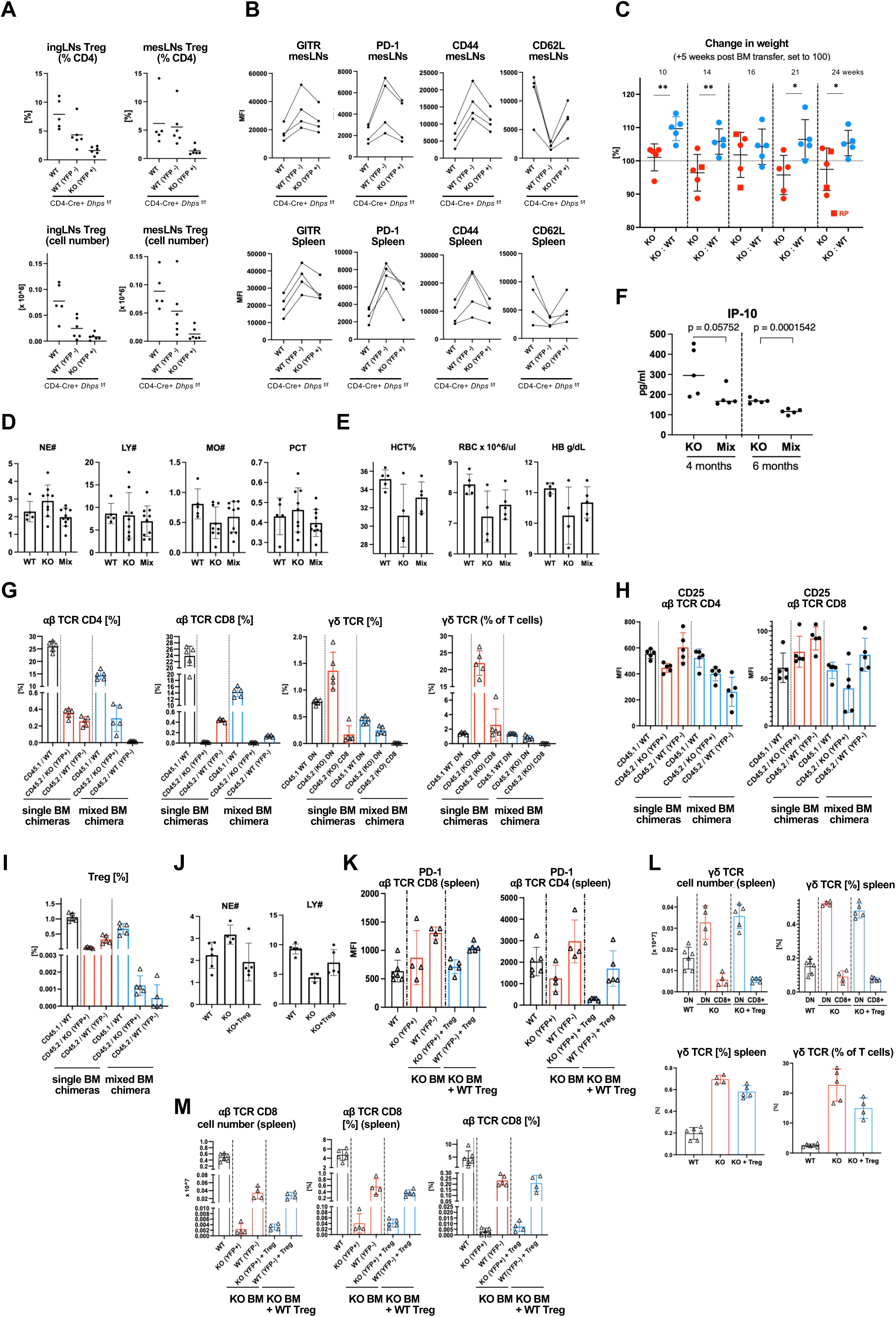
Dysfunctional Treg contribute to IBD development in CD4-Cre DHPS KO mice. **A, B,** Treg from WT mice (WT, CD4-Cre^neg^ *Dhps* ^f/f^ loxP-STOP-loxP Cre EYFP), or KO mice (CD4-Cre^+^ *Dhps* ^f/f^ loxP-STOP-loxP Cre EYFP): DHPS KO (KO YFP+) and WT escapees (WT YFP-). **A**, Number and percentage of Treg in inguinal and mesenteric lymph nodes. **B**, Surface expression of activation markers on Treg of mesenteric lymph nodes or spleens. **C**, Normalized body mass of Rag1 KO BM chimeras (single BM: WT (CD45.1) or CD4-Cre KO (CD4-Cre^+^ *Dhps* ^f/f^ CD45.2); mixed BM chimera of WT:KO 1:1; 100 – normalized body mass 5 weeks after BM transfer) RP – mouse developed rectal prolapse, * p<0.05, **p<0.01. **D**, Number of monocytes (MO). Neutrophils (NE), lymphocytes (LY) or concentration of procalcitonin (PCT) in blood of BM-transferred Rag1 KO animals (2 experiments combined. 8 or 10 months after BM transfer; WT, KO – single BM chimeras; Mix-WT:KO BN chimera). **E, F,** Hematocrit (HCT), red blood cell count (RBC) and hemoglobin (HB) (**E**) or IP-10 concentration (**F**) in blood of BM-transferred Rag1 KO animals (WT mice: CD45.1, WT - DHPS WT cells; KO mice: CD4-Cre^+^ *Dhps* ^f/f^ loxP-STOP-loxP Cre EYFP CD45.2, KO – DHPS KO cells; WT(KO) – DHPS WT escapees). **G**, Percentage of CD4 or CD8 αβ T cells and γδ T cells of all cells in blood of Rag1 KO BM chimera mice, 20 weeks after BM transfer**. H, I,** Percentage of Treg (**I**) or CD25 surface expression (staining intensity, MFI, **J**) in blood of Rag1 KO BM chimera mice, 20 weeks after BM transfer. **J-M**, Rag1 KO BM chimera mice (DHPS WT – CD4-Cre^neg^ *Dhps* ^f/f^ loxP-STOP-loxP Cre EYFP; DHPS KO - CD4-Cre^+^ *Dhps* ^f/f^ loxP-STOP-loxP Cre EYFP CD45.2) upon transfer of functional Treg (YFP+ CD45.1). **J**, Number of neutrophils (NE) and lymphocytes (LY) in blood. **K**, PD-1 surface expression (staining intensity, MFI). **L, M,** Cell number and percentage of CD8 αβ T cells (N) and γδ T cells (M) in spleens (7 weeks after Treg transfer) or blood (2 weeks after Treg transfer).

**Supplementary Figure 6.**
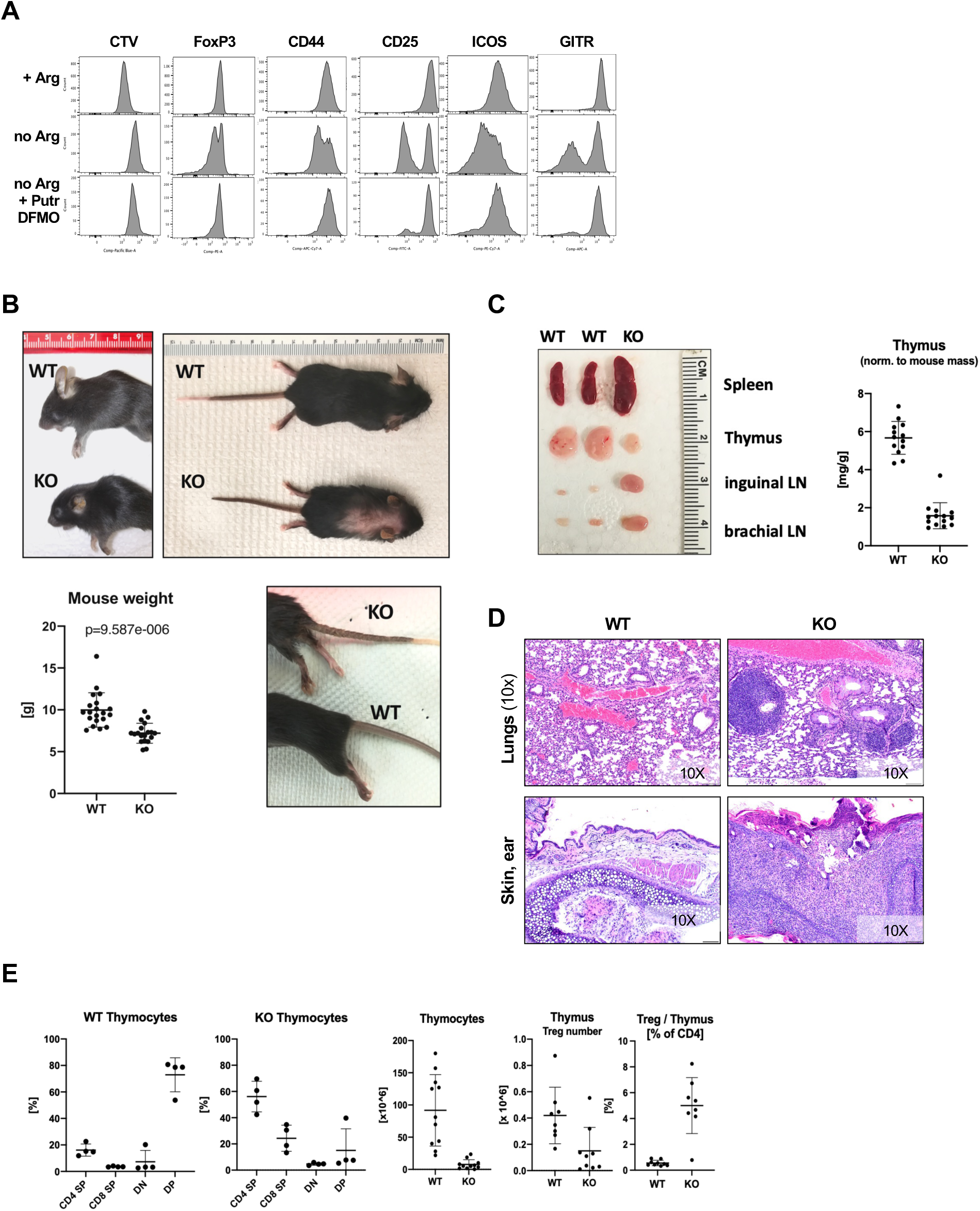
DHPS-deficiency in Treg results in generalized inflammation and autoinflammatory disease (FoxP3-Cre-YFP ^Tg+/Tg+^ *Dhps* ^f/f^ females or FoxP3-Cre-YFP ^Tg+/Y^ *Dhps* ^f/f^ males). **A**, Naïve CD4 T cells were CD28/CD3 activated/differentiated to iTreg (+ IL-2/TGFβ) for 2 days, next CTV-stained and transferred to +/− Arg +/− 1mM Putrescine/3mM DFMO media (+ IL-2/TGFβ) and activated/differentiated for additional 2 days. Cells were then stained accordingly and analyzed by FACS. B, “Scurfy” phenotype of KO mice. C, Splenomegaly, lymphadenopathy and thymic involution in KO mice. D, Immune infiltration in lungs and ear skin of KO mice – H&E staining. E, FACS plot showing FoxP3^+^ / YFP^+^ Treg in spleens of FoxP3-Cre-YFP DHPS KO mice. F, Generation of DHPS KO Treg in thymi of autoimmune disease-afflicted Treg-specific KO mice or WT littermate controls. G, Percentage of DHPS KO Treg (% of CD4) in spleens, inguinal and brachial lymph nodes of disease-afflicted animals.

**Supplementary Figure 7.**
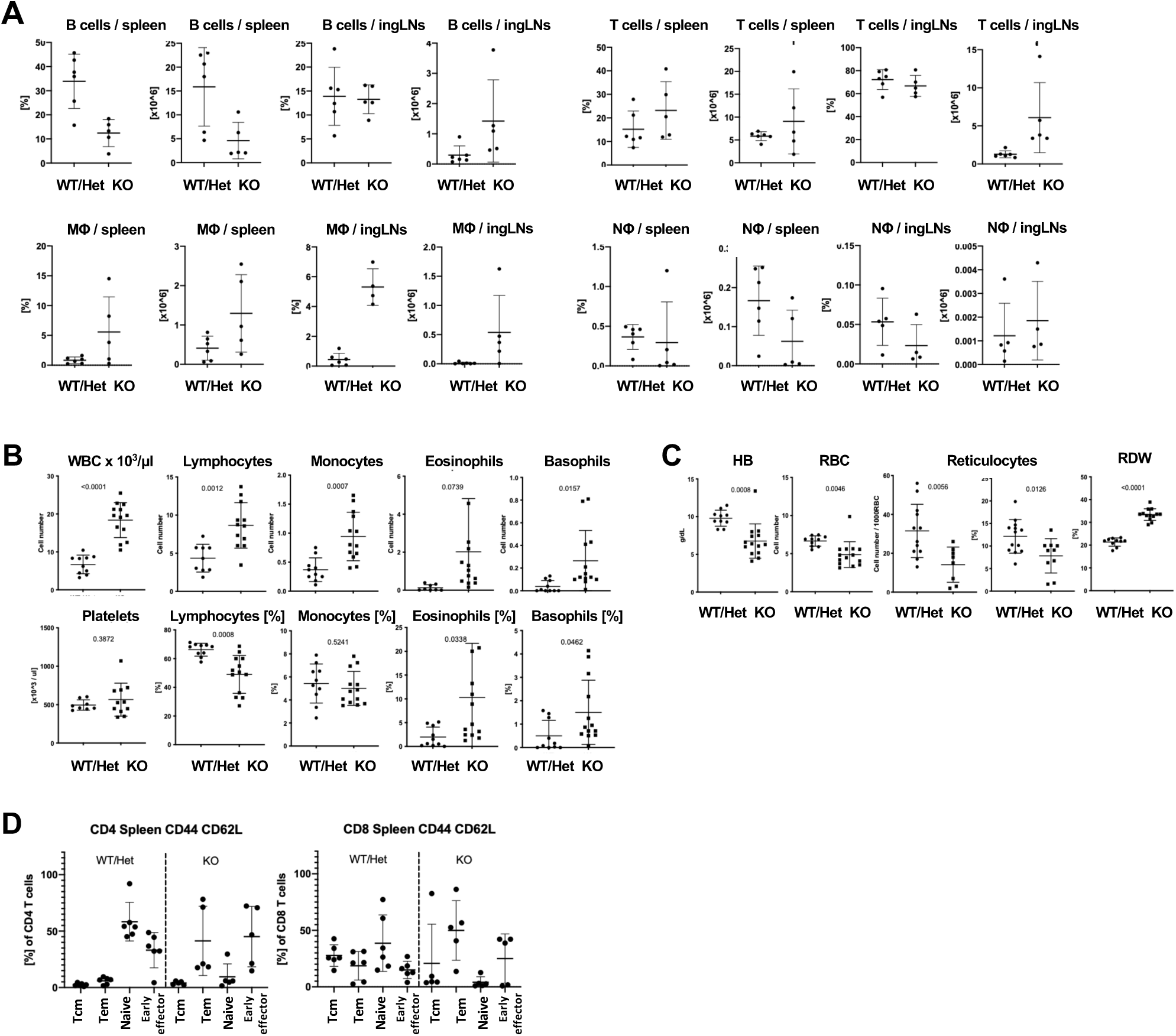
Inflammation and T cell activation in autoimmune disease-afflicted FoxP3-Cre-YFP DHPS KO mice (FoxP3-Cre-YFP ^Tg+/Tg+^ *Dhps* ^f/f^ females or FoxP3-Cre-YFP ^Tg+/Y^ *Dhps* ^f/f^ males). **A**, Cell numbers and percentage of B cells, T cells, macrophages (MΦ) and neutrophils (NΦ) in spleens and inguinal lymph nodes. B, Blood cell counts and percentage. C, Hematological parameters: hemoglobin (HB), red blood cells (RBC), reticulocytes, RDW (red blood cell distribution width). D, CD4 and CD8 γδ T cell activation according to CD44 and CD662L markers: Tcm - CD44 high/CD62L high, Tem – CD44 high/CD62L low, Naïve – CD44 low/CD62L low, Early effector – CD44 low/CD62L high. E, Spleen sections and T cell zones (CD3 staining). F, FoxP3 staining in T cell zones (CD3 staining).

**Supplementary Figure 8.**
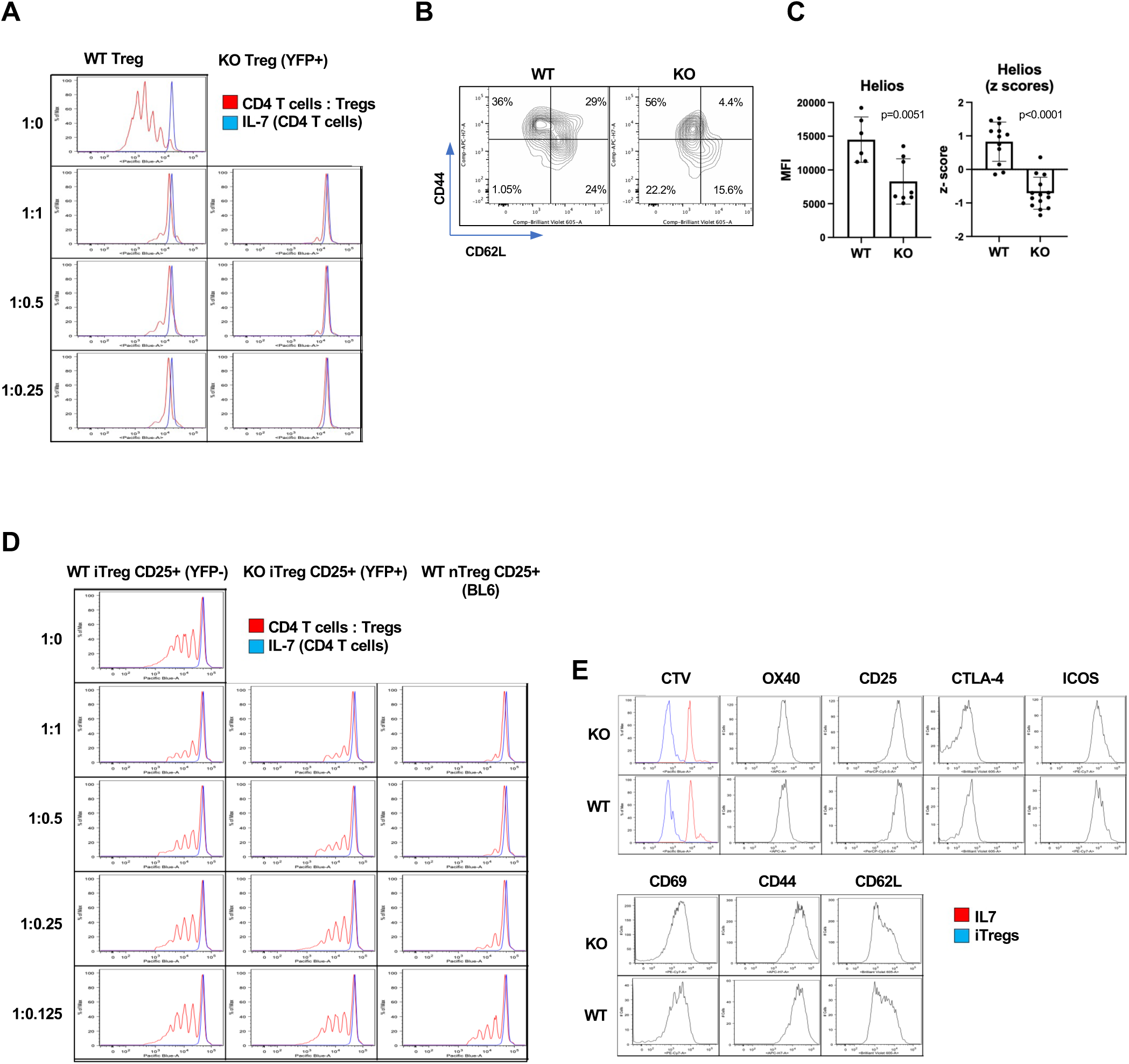
DHPS KO inducible Treg (iTreg) are functional. **A-C,** Disease-afflicted FoxP3-Cre-YFP KO mice (FoxP3-Cre-YFP ^Tg+/Tg+^ *Dhps* ^f/f^ females or FoxP3-Cre-YFP ^Tg+/Y^ *Dhps* ^f/f^ males). **A,** KO Treg (YFP+) suppress proliferation of activated naïve WT CD4 T cells (red – proliferation of activated, naïve CD4 WT T cells (CTV); blue – IL-7 treated, non-activated naïve CD4 WT T cells; left side – proportion of naïve CD4 T cells: WT (FoxP3-Cre-YFP ^neg^ *Dhps* ^f/f^) or KO Treg). **B**, Activation of KO Treg – FACS plots of CD44/CD62L exemplary staining. **C,** KO Treg from inflamed peripheral immune organs are skewed towards iTreg according to intracellular Helios levels (intensity of intracellular staining – MFI; z-scores calculated for independent experiments/stainings). **D**, iTreg generated from naïve CD4 T cells of FoxP3-Cre-YFP ^Tg+/X^ *Dhps* ^f/f^ CD45.2 healthy, mosaic females suppress proliferation of activated naïve WT CD4 CD45.1 T cells (labeling as in A, Treg CD4+ CD25 high /YFP expression (YFP-: WT iTreg; YFP+: KO iTreg; control - WT nTreg CD4+ CD25 high from WT BL6 mice. **E**, Surface expression of activation markers of iTreg as in (**D**).

**Supplementary Figure 9.**
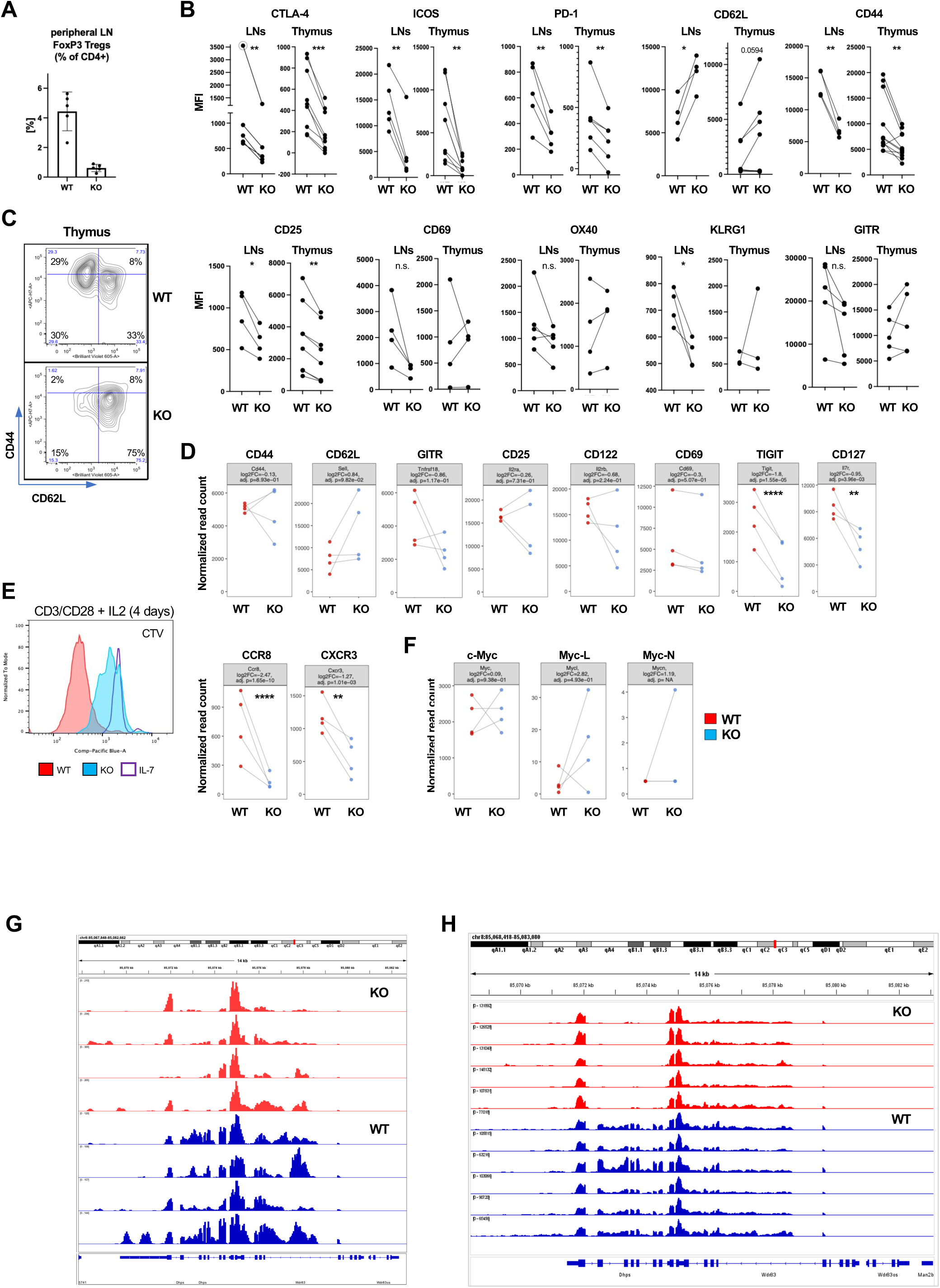
Impaired activation of DHPS KO nTreg from FoxP3-Cre-YFP ^Tg+/X^ *Dhps* ^f/f^ healthy, mosaic mice. **A,** Proportion of KO (YFP^+^) Treg vs. WT (YFP^−^) Treg in peripheral lymph nodes of mosaic mice. **B,** Surface expression of activation markers (staining intensity, MFI) of KO (YFP^+^) Treg vs. WT (YFP^−^) Treg of mosaic, healthy mice (each mosaic mouse – sample pair); paired, two-sided, two-tailed Student’s t test; * *p*<0.05, ** *p*<0.01, *** *p*<0.001, circled value – outlier, Grubbs’s test (α=0.05). **C**, Impaired activation of thymic KO Treg – FACS plots of CD44/CD62L exemplary staining. **D,** Gene expression (RNAseq) of Treg activation markers in peripheral nTreg from healthy DHPS WT/KO mosaic mice (each mosaic mouse – sample pair); Paired, two-sided, two-tailed Student’s *t*-test * *p*<0.05, ** *p*<0.01, *** *p*<0.001. **E**, Proliferation (CTV) of KO (YFP^+^) Treg vs. WT (YFP^−^) Treg after CD3/28 activation + IL-2 for 4 days. **F**, Levels of c-Myc, Myc-L and Myc-N transcripts (RNAseq). **G**, **H**, Control of DHPS KO of peripheral (**G**) and thymic (**H**) Treg samples used for RNAseq analysis.

**Supplementary Figure 10.**
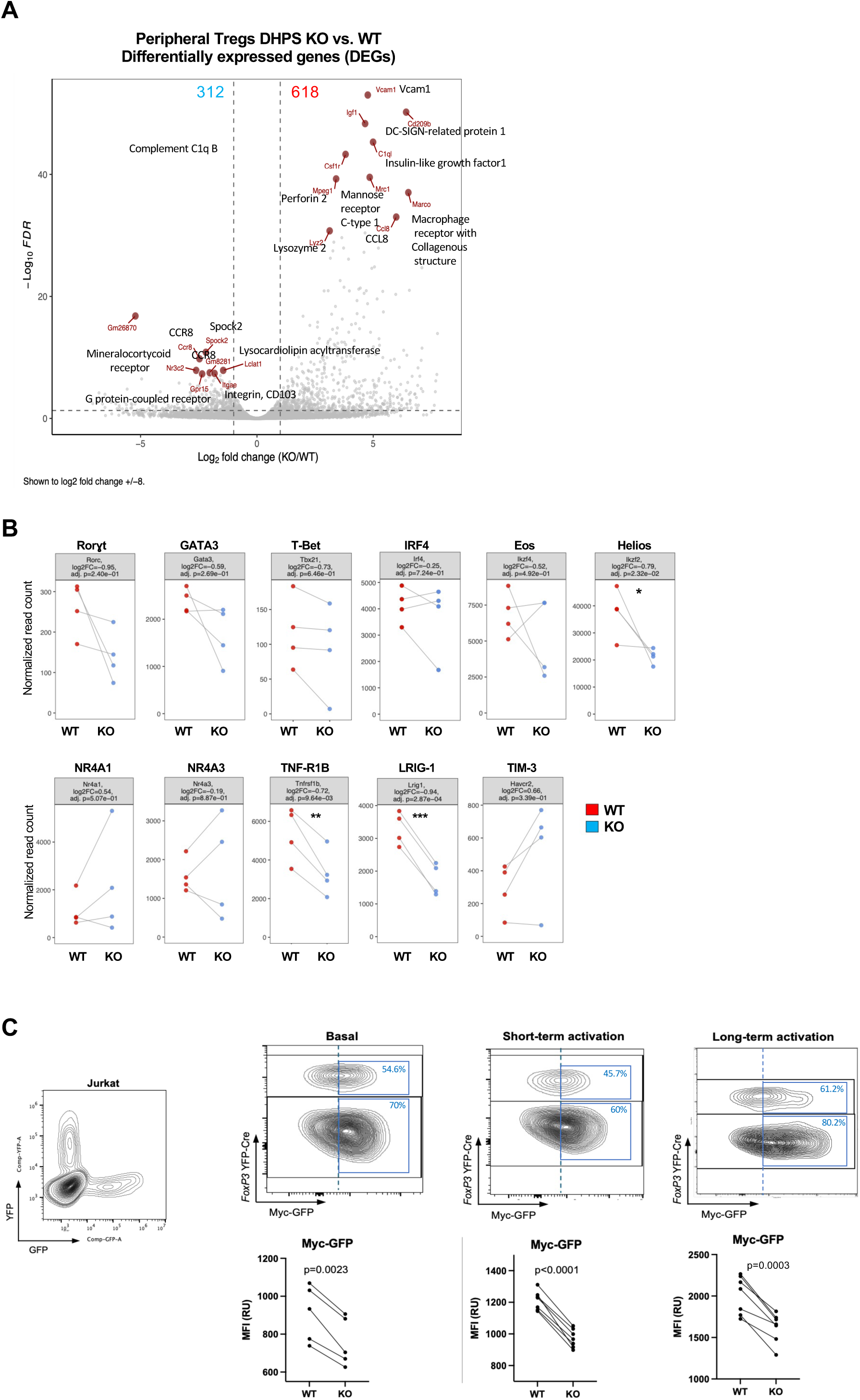
Impaired differentiation of peripheral DHPS KO nTreg of FoxP3-Cre-YFP ^Tg+/X^ *Dhps* ^f/f^ healthy, mosaic mice. **A,** Differentially expressed genes (DEGs) of KO (YFP^+^) Treg vs. WT (YFP^−^) Treg of mosaic, healthy mice. **B**, GSEA of cancer hallmark gene sets KO (YFP^+^) Treg vs. WT (YFP^−^) Treg of mosaic, healthy mice. **C,** Gene expression (RNAseq) of T cell and Treg differentiation genes in (each mosaic mouse – sample pair); paired, two-sided, two-tailed Student’s *t* test * *p*<0.05, ** *p*<0.01, *** *p*<0.001. **D**, Left panel, spectral flow cytometry-based differentiation between two populations of Jurkat T cells stably expressing YFP and GFP, respectively. Right panel, spectral flow cytometry-assessed protein levels of EGFP-Myc (exemplary plots and independent experiments-MFI) in WT (YFP^−^) and KO (YFP^+^) peripheral nTreg cells isolated from FoxP3-Cre-YFP ^Tg+/X^ Dhps ^f/f^ x EGFP-Myc ^Tg+^ mosaic females at basal, non-activated state and after short term (3-4h) or long-term (o/n) activation (CD3/CD28, IL-2 500U/ml).

**Supplementary Figure 11.**
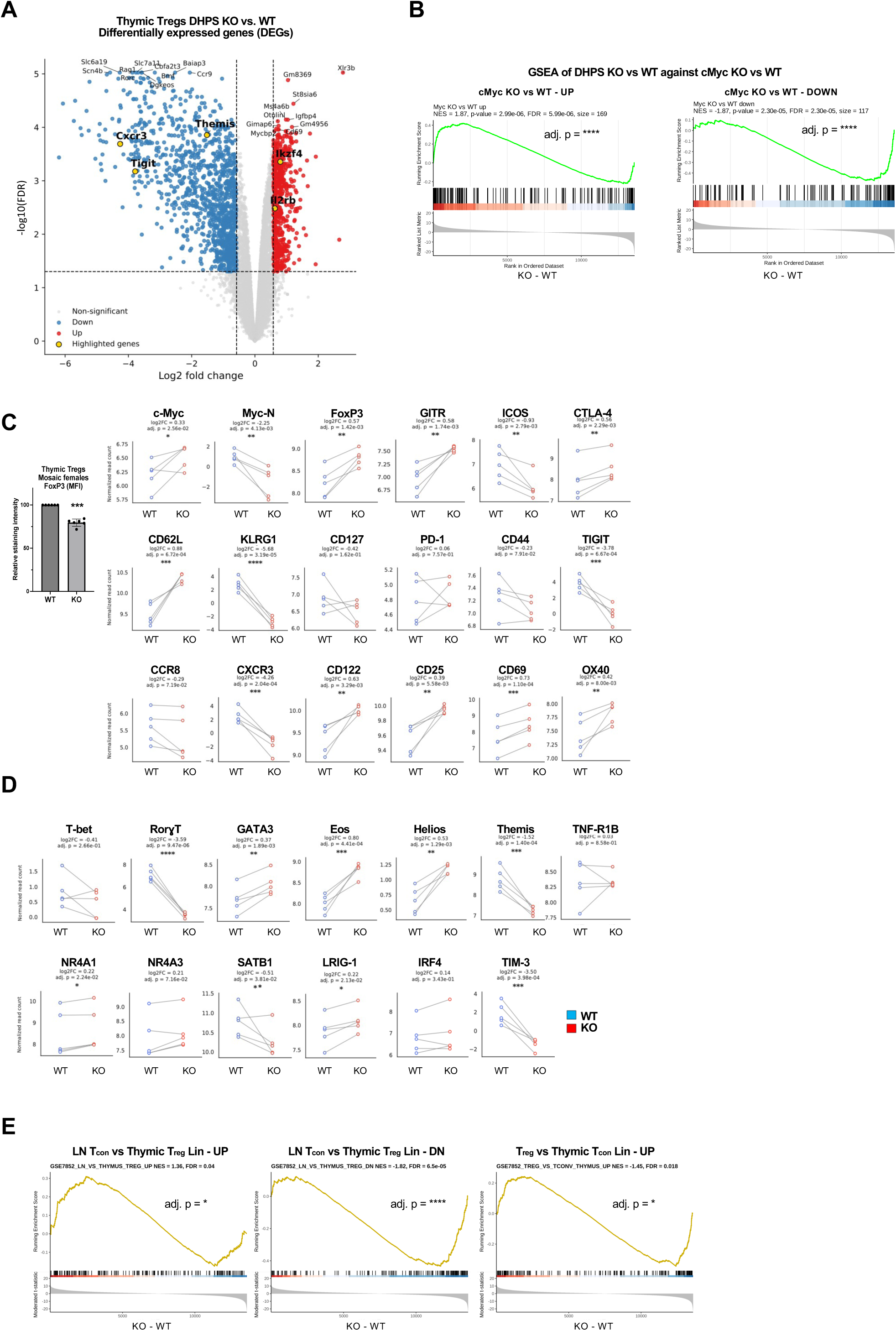
Impaired differentiation of thymic DHPS KO nTreg of FoxP3-Cre-YFP ^Tg+/X^ *Dhps* ^f/f^ healthy, mosaic mice. **A**, Differentially expressed genes (DEGs) of WT (YFP^−^) Treg vs. DHPS KO (YFP^+^) of thymic Treg of mosaic, healthy mice. B, GSEA of KO DHPS (YFP^+^) vs WT (YFP^−^) thymic nTreg from mosaic mice against Treg c-Myc KO vs WT from Treg-specific c-MYc KO mice ^21^. C, D, Protein (FoxP3 intracellular staining) and gene expression levels (RNAseq) of Treg activation markers and differentiation genes in thymic nTreg from healthy DHPS WT/KO mosaic mice (E, F, each mosaic mouse – paired, two-sided, two-tailed Student’s *t* test); * *p*<0.05, ** *p*<0.01, *** *p*<0.001. G, GSEA of KO (YFP^+^) vs WT (YFP^−^) in Treg vs. Tcon gene expression signatures. E, GSEA of KO (YFP^+^) vs. WT (YFP^−^) thymic nTreg for thymic Treg vs. peripheral Tcon gene expression signatures.

**Table 1.** Pathology analysis - inflammation in colon and rectum of CD4-Cre ^Tg+^ x DHPS ^f/f^ male and female mice.

| **Colon** |  |  |  |  |  |
| **Disease progression** | **Site** | **Diagnosis** | **Modifiers** | **Distribution** | **Severity** |
|---|---|---|---|---|---|
| 2-3 months | Distal (in 1/4 also Proximal) | Hyperplasia | Mucosal | Diffuse | Mild to Moderate (+2 to +3) |
| 4-5 months | Distal and Proximal (Lamina Propria) | Hyperplasia, Inflammation (Neutrophilic, Lymphoplasmatic) | Mucosal, Adematous | Diffuse to Multi-Focal to Segmental | Moderate (+3) to Marked (+4) |
| **Rectum** |  |  |  |  |  |
| **Disease progression** | **Site** | **Diagnosis** | **Modifiers** | **Distribution** | **Severity** |
| 2-3 months | Lamina propria | Erosion, Inflammation, Prolapse | Mostly neutrophilic, plasmatic (in 1 lymphocytic too) | Diffuse | Mild to Moderate (+2 to +3) |
| 4-5 months | Lamina propria | Erosion, Inflammation, Prolapse | Neutrophilic | Regional | Moderate (+3) |

**Table 2.**
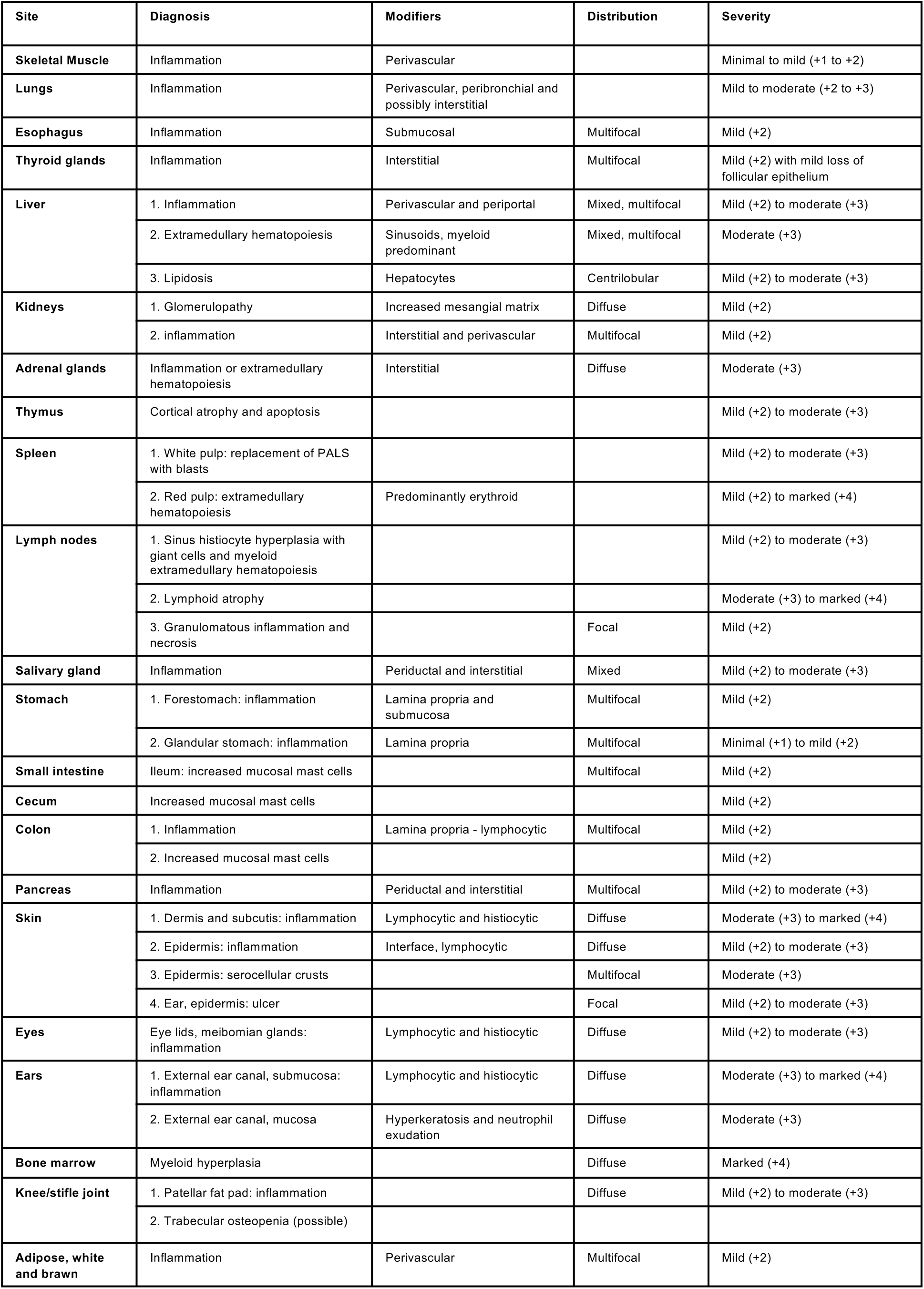
Pathology analysis – multiorgan inflammation of FoxP3-Cre^Tg+/Tg+^ x DHPS ^f/f^ female and FoxP3-Cre^Y/Tg+^ x DHPS ^f/f^ male mice.

| **Site** | **Diagnosis** | **Modifiers** | **Distribution** | **Severity** |
|---|---|---|---|---|
| **Skeletal Muscle** | Inflammation | Perivascular |  | Minimal to mild (+1 to +2) |
| **Lungs** | Inflammation | Perivascular, peribronchial and possibly interstitial |  | Mild to moderate (+2 to +3) |
| **Esophagus** | Inflammation | Submucosal | Multifocal | Mild (+2) |
| **Thyroid glands** | Inflammation | Interstitial | Multifocal | Mild (+2) with mild loss of follicular epithelium |
| **Liver** | 1. Inflammation | Perivascular and periportal | Mixed, multifocal | Mild (+2) to moderate (+3) |
|  | 2. Extramedullary hematopoiesis | Sinusoids, myeloid predominant | Mixed, multifocal | Moderate (+3) |
|  | 3. Lipidosis | Hepatocytes | Centrilobular | Mild (+2) to moderate (+3) |
| **Kidneys** | 1. Glomerulopathy | Increased mesangial matrix | Diffuse | Mild (+2) |
|  | 2. inflammation | Interstitial and perivascular | Multifocal | Mild (+2) |
| **Adrenal glands** | Inflammation or extramedullary hematopoiesis | Interstitial | Diffuse | Moderate (+3) |
| **Thymus** | Cortical atrophy and apoptosis |  |  | Mild (+2) to moderate (+3) |
| **Spleen** | 1. White pulp: replacement of PALS with blasts |  |  | Mild (+2) to moderate (+3) |
|  | 2. Red pulp: extramedullary hematopoiesis | Predominantly erythroid |  | Mild (+2) to marked (+4) |
| **Lymph nodes** | 1. Sinus histiocyte hyperplasia with giant cells and myeloid extramedullary hematopoiesis |  |  | Mild (+2) to moderate (+3) |
|  | 2. Lymphoid atrophy |  |  | Moderate (+3) to marked (+4) |
|  | 3. Granulomatous inflammation and necrosis |  | Focal | Mild (+2) |
| **Salivary gland** | Inflammation | Periductal and interstitial | Mixed | Mild (+2) to moderate (+3) |
| **Stomach** | 1. Forestomach: inflammation | Lamina propria and submucosa | Multifocal | Mild (+2) |
|  | 2. Glandular stomach: inflammation | Lamina propria | Multifocal | Minimal (+1) to mild (+2) |
| **Small intestine** | Ileum: increased mucosal mast cells |  | Multifocal | Mild (+2) |
| **Cecum** | Increased mucosal mast cells |  |  | Mild (+2) |
| **Colon** | 1. Inflammation | Lamina propria - lymphocytic | Multifocal | Mild (+2) |
|  | 2. Increased mucosal mast cells |  |  | Mild (+2) |
| **Pancreas** | Inflammation | Periductal and interstitial | Multifocal | Mild (+2) to moderate (+3) |
| **Skin** | 1. Dermis and subcutis: inflammation | Lymphocytic and histiocytic | Diffuse | Moderate (+3) to marked (+4) |
|  | 2. Epidermis: inflammation | Interface, lymphocytic | Diffuse | Mild (+2) to moderate (+3) |
|  | 3. Epidermis: serocellular crusts |  | Multifocal | Moderate (+3) |
|  | 4. Ear, epidermis: ulcer |  | Focal | Mild (+2) to moderate (+3) |
| **Eyes** | Eye lids, meibomian glands: inflammation | Lymphocytic and histiocytic | Diffuse | Mild (+2) to moderate (+3) |
| **Ears** | 1. External ear canal, submucosa: inflammation | Lymphocytic and histiocytic | Diffuse | Moderate (+3) to marked (+4) |
|  | 2. External ear canal, mucosa | Hyperkeratosis and neutrophil exudation | Diffuse | Moderate (+3) |
| **Bone marrow** | Myeloid hyperplasia |  | Diffuse | Marked (+4) |
| **Knee/stifle joint** | 1. Patellar fat pad: inflammation |  | Diffuse | Mild (+2) to moderate (+3) |
|  | 2. Trabecular osteopenia (possible) |  |  |  |
| **Adipose, white and brawn** | Inflammation | Perivascular | Multifocal | Mild (+2) |

**Table 3.** SIM conditions for GC-MS detection of polyamines in Jurkat T cells.

|  |  |  |
|---|---|---|
| **Group 1**<br>5 – 8 min | **Putrescine**<br>m / z 166<br>**m / z 355 (and +4 for labeled)**<br>m / z 424 | Dwell time<br>100 ms |
| **Group 2**<br>8-13 min | **DAH**<br>**m / z 397**<br>m / z 466 | Dwell time<br>200 ms |
| **Group 3**<br>13 – 16 min | **Spermidine**<br>m / z 295<br>**m / z 480 (and +4 for labeled)**<br>m / z 553 | Dwell time<br>200 ms |
| **Group 4**<br>16 – 25 min | **Spermine**<br>m / z 424<br>**m / z 609 (and +4 for labeled)**<br>m / z 682 | Dwell time<br>200 ms |

**Table 4.** SIM conditions for LC-MS detection of polyamines in T cells.

| **Mass [m/z]** | **Polarity** | **Start [min]** | **End [min]** | **Comment** |
|---|---|---|---|---|
| 215.10490 | Positive | 12.00 | 15.00 | Put [M+0[13C]+2AQC+2H] |
| 216.11360 | Positive | 12.00 | 15.00 | Put [M+1[13C]+2AQC+2H] |
| 217.12220 | Positive | 12.00 | 15.00 | Put [M+2[13C]+2AQC+2H] |
| 218.13090 | Positive | 12.00 | 15.00 | Put [M+3[13C]+2AQC+2H] |
| 219.13960 | Positive | 12.00 | 15.00 | Put [M+4[13C]+2AQC+2H] |
| 219.4408 | Positive | 14.5 | 17.5 | Spd [M+0[13C]+3AQC+3H] |
| 220.4495 | Positive | 14.5 | 17.5 | Spd [M+1[13C]+3AQC+3H] |
| 221.4581 | Positive | 14.5 | 17.5 | Spd [M+2[13C]+3AQC+3H] |
| 222.4668 | Positive | 14.5 | 17.5 | Spd [M+3[13C]+3AQC+3H] |
| 223.4755 | Positive | 14.5 | 17.5 | Spd [M+4[13C]+3AQC+3H] |
| 224.4841 | Positive | 14.5 | 17.5 | Spd [M+5[13C]+3AQC+3H] |
| 225.4928 | Positive | 14.5 | 17.5 | Spd [M+6[13C]+3AQC+3H] |
| 226.5015 | Positive | 14.5 | 17.5 | Spd [M+7[13C]+3AQC+3H] |
| 221.6088 | Positive | 16.0 | 20.0 | Spm [M+0[13C]+4AQC+4H] |
| 222.6175 | Positive | 16.0 | 20.0 | Spm [M+1[13C]+4AQC+4H] |
| 223.6261 | Positive | 16.0 | 20.0 | Spm [M+2[13C]+4AQC+4H] |
| 224.6348 | Positive | 16.0 | 20.0 | Spm [M+3[13C]+4AQC+4H] |
| 225.6435 | Positive | 16.0 | 20.0 | Spm [M+4[13C]+4AQC+4H] |
| 226.6521 | Positive | 16.0 | 20.0 | Spm [M+5[13C]+4AQC+4H] |
| 227.6608 | Positive | 16.0 | 20.0 | Spm [M+6[13C]+4AQC+4H] |
| 228.6695 | Positive | 16.0 | 20.0 | Spm [M+7[13C]+4AQC+4H] |
| 229.6781 | Positive | 16.0 | 20.0 | Spm [M+8[13C]+4AQC+4H] |
| 230.6868 | Positive | 16.0 | 20.0 | Spm [M+9[13C]+4AQC+4H] |
| 231.6954 | Positive | 16.0 | 20.0 | Spm [M+10[13C]+4AQC+4H] |
| 237.09930 | Positive | 11.00 | 14.00 | Orn [M+0[13C]+2AQC+2H] |
| 238.10800 | Positive | 11.00 | 14.00 | Orn [M+1[13C]+2AQC+2H] |
| 239.11660 | Positive | 11.00 | 14.00 | Orn [M+2[13C]+2AQC+2H] |
| 240.12530 | Positive | 11.00 | 14.00 | Orn [M+3[13C]+2AQC+2H] |
| 241.13400 | Positive | 11.00 | 14.00 | Orn [M+4[13C]+2AQC+2H] |
| 242.14260 | Positive | 11.00 | 14.00 | Orn [M+5[13C]+2AQC+2H] |
| 286.11740 | Positive | 8.50 | 11.00 | Pro [M+0[13C]+1AQC+H] |
| 287.12610 | Positive | 8.50 | 11.00 | Pro [M+1[13C]+1AQC+H] |
| 288.13470 | Positive | 8.50 | 11.00 | Pro [M+2[13C]+1AQC+H] |
| 289.14340 | Positive | 8.50 | 11.00 | Pro [M+3[13C]+1AQC+H] |
| 290.15210 | Positive | 8.50 | 11.00 | Pro [M+4[13C]+1AQC+H] |
| 291.16070 | Positive | 8.50 | 11.00 | Pro [M+5[13C]+1AQC+H] |
| 317.12300 | Positive | 4.50 | 7.50 | Gln [M+0[13C]+1AQC+H] |
| 318.13170 | Positive | 4.50 | 7.50 | Gln [M+1[13C]+1AQC+H] |
| 319.14030 | Positive | 4.50 | 7.50 | Gln [M+2[13C]+1AQC+H] |
| 320.14900 | Positive | 4.50 | 7.50 | Gln [M+3[13C]+1AQC+H] |
| 321.15770 | Positive | 4.50 | 7.50 | Gln [M+4[13C]+1AQC+H] |
| 322.16630 | Positive | 4.50 | 7.50 | Gln [M+5[13C]+1AQC+H] |
| 318.10700 | Positive | 5.50 | 9.00 | Glu [M+0[13C]+1AQC+H] |
| 319.11570 | Positive | 5.50 | 9.00 | Glu [M+1[13C]+1AQC+H] |
| 320.12430 | Positive | 5.50 | 9.00 | Glu [M+2[13C]+1AQC+H] |
| 321.13300 | Positive | 5.50 | 9.00 | Glu [M+3[13C]+1AQC+H] |
| 322.14170 | Positive | 5.50 | 9.00 | Glu [M+4[13C]+1AQC+H] |
| 323.15030 | Positive | 5.50 | 9.00 | Glu [M+5[13C]+1AQC+H] |
| 320.10490 | Positive | 12.00 | 14.50 | Met [M+1AQC+H] |
| 325.14820 | Positive | 12.00 | 14.50 | Met [M+5[13C]+1AQC+H] |
| 345.16550 | Positive | 3.00 | 8.00 | Arg [M+1AQC+H] |
| 351.21750 | Positive | 3.00 | 8.00 | Arg [M+6[13C]+1AQC+H] |
| 346.1494 | Positive | 6.0 | 8.5 | Citrulline [M+0[13C]+1AQC+1H] |
| 347.1581 | Positive | 6.0 | 8.5 | Citrulline [M+1[13C]+1AQC+1H] |
| 348.1667 | Positive | 6.0 | 8.5 | Citrulline [M+2[13C]+1AQC+1H] |
| 349.1754 | Positive | 6.0 | 8.5 | Citrulline [M+3[13C]+1AQC+1H] |
| 350.1841 | Positive | 6.0 | 8.5 | Citrulline [M+4[13C]+1AQC+1H] |
| 351.1927 | Positive | 6.0 | 8.5 | Citrulline [M+5[13C]+1AQC+1H] |
| 352.2014 | Positive | 6.0 | 8.5 | Citrulline [M+6[13C]+1AQC+1H] |

